# SEAMS: Compiling atomic interface chemistry for zero-shot biomolecular reasoning and agent workflows

**DOI:** 10.64898/2026.12.07.772006

**Authors:** Wei Xia, Zhenjia Gan, Shuangyan He, Yuanqing Wang, John Z. H. Zhang, Yuzhi Xu

## Abstract

Large language models (LLMs) are entering biomolecular research, yet reasoning over three-dimensional molecular interfaces remains constrained by how structure is represented. Raw atomic coordinates inflate context and obscure interfacial chemistry, whereas scalar predictors hide the contacts governing recognition. Here, we present SEAMS (Semantic Encoding Across Molecular Surfaces), a deterministic compiler that distills biomolecular complexes into compact (< 0.5% of coordinate tokens), partner-resolved, and auditable chemical records without retraining. Across masked protein interfaces, SEAMS outperformed sequence, coordinate, explicit-geometry, and FoldX baselines, nearly doubled antibody–antigen ranking accuracy, and separated structural reasoning from complex recall. On multi-site double-mutant cycles, where sequence prompts carry minimal signal, SEAMS doubled correlation with experiment (*r* = 0.33 to 0.66) while defining the static limit of inter-site coupling. Across 2,150 enzyme kinetics records, pocket compilation corrected deleterious bias and resolved substrate selectivity. In agent workflows, precompiled records halved external queries, improved AlphaFold 3 library ranking and blind pose selection, and supplied explicit atom pairs for molecular dynamics. SEAMS establishes compiled interface chemistry as a compact, verifiable foundation for biomolecular reasoning and design.

## Introduction

Advances in structure prediction and generative sequence design have substantially expanded the range of proteins and biomolecular complexes accessible to computational engineering [1–6]. In parallel, general-purpose large language models (LLMs) are being adopted to rank variants, annotate functional sites, propose *de novo* binders, and orchestrate multi-step analysis workflows as tool-using agents [7–12]. As candidate generation accelerates, prioritizing which substitutions, substrates, or modeled poses preserve functional recognition at a three-dimensional interface has become a central bottleneck. Binding affinity and catalytic selectivity are rarely distributed evenly across a contact surface; rather, they concentrate in localized hot-spot residues whose energetic contribution depends on which heavy atoms contact the opposing partner [13–15].

Existing computational methods leave a gap between scalar prediction and atomic interface reasoning. Empirical force fields and learned structural models estimate changes in binding free energy or catalytic turnover from local environments [16–24], but a single scalar score does not identify which contacts are preserved, weakened, or lost, nor which atom pairs distinguish competing substrates or poses. General-purpose LLMs face two complementary obstacles at molecular interfaces. Given only sequences or mutation labels, zero-shot variant ranking plateaus below specialist predictors even as test-time compute increases [7, 8], leaving frozen models reliant on generic substitution priors or memorized database entries. Supplying raw atomic coordinates does not eliminate this limitation: frontier structural-biology agents that perform well on database lookup exhibit high error rates when extracting geometry directly from coordinates [25], while full coordinate files occupy tens of thousands of tokens and force repeated tool calls under fixed query budgets. Recent work demonstrated that compact biological evidence improves zero-shot single-protein fitness reasoning without parameter adaptation [26]. Extending zero-shot reasoning to three-dimensional molecular interfaces imposes a stricter requirement: the representation must resolve heavy-atom chemistry across opposing binding partners, track how contacts change upon substitution, and stay compact enough to support candidate-wide comparison before inference.

Here, we present Semantic Encoding Across Molecular Surfaces (SEAMS), a deterministic, rule-based compiler that converts three-dimensional molecular coordinates into a compact, partner-resolved chemical representation prior to inference. For each candidate edit or complex, SEAMS compiles four verifiable elements from reference coordinates: binding-induced burial, side-chain property changes, heavy-atom partner contacts before and after side-chain projection, and deposited atom provenance (*π*). Across protein interfaces, compiled records reduce structural input length 220- to 700-fold relative to interacting-chain PDB ATOM text (0.14% to 0.45% of tokens). Because the rules operate directly on heavy-atom identities and distances, one representation spans protein–protein interfaces, antibody–antigen loops, enzyme–substrate active sites, and protein–nucleic acid complexes without retraining. The same records feed frozen LLMs, lightweight supervised regressors, and tool-using agents, while exact atom identifiers allow structural claims to be checked against source coordinates and carried into downstream simulation.

We evaluated SEAMS across five regimes spanning binding affinity, enzyme catalysis, agent workflows, and molecular dynamics [27–29]. On identifier-masked single substitutions, SEAMS substantially outperformed sequence-only, raw-coordinate, explicit-geometry, and FoldX 5.1 baselines across LLM families and cleanly separated structural generalization from complex-identity memorization. Paired double-mutant cycles and 2,150 enzyme kinetics records showed that static heavy-atom compilation composes accurately for additive binding penalties, nearly triples accuracy on near-wild-type enzyme variants, and resolves substrate selectivity inaccessible to enzyme-only models, while consistently demarcating conformational reorganization, nonadditive coupling, and catalytic rate enhancement as the physical boundary of fixed reference structures. Finally, in interactive agent workflows, precompiled records halved redundant structural queries, improved full-list ranking across AlphaFold 3–modeled variant libraries, raised native-contact recovery in blind pose selection by approximately 20 percentage points, and exported explicit heavy-atom pairs for proof-of-concept molecular dynamics.

## Results

### A compact, cross-modal chemical representation for three-dimensional interfaces

Atomic coordinate files and language-model token streams encode three-dimensional chemistry poorly for one another. External energy calculators return a scalar score without identifying which chemical groups produce binding, whereas raw coordinate files flood the context with Cartesian coordinates from which frontier agents struggle to extract accurate interatomic geometry [25]. Assessing how a substitution or ligand alters recognition requires knowing which functional groups face the binding partner, how deeply the site is buried, and which interactions depend on the replaced side chain. We developed Semantic Encoding Across Molecular Surfaces (SEAMS) to perform this geometric analysis deterministically before inference and supply a compact, traceable chemical record for downstream reasoning (Fig. 1).

**Figure 1.**
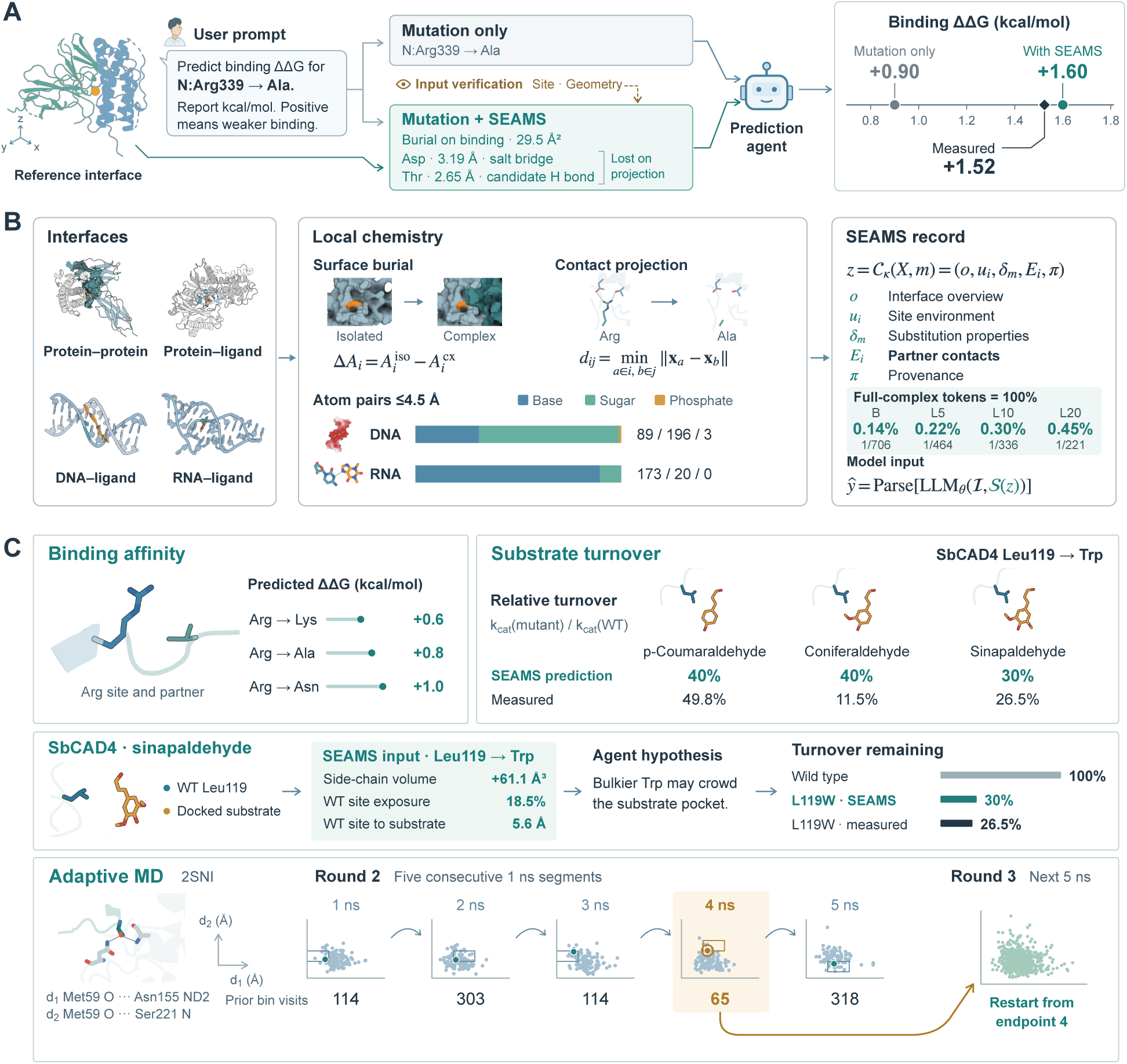
Semantic Encoding Across Molecular Surfaces (SEAMS). **(A)** Paired zero-shot prediction for a masked Arg-to-Ala substitution at a hormone–receptor interface. Supplying the precompiled record of site burial and projected partner contacts shifts the mean prediction across three calls (circles) from +0.90 to +1.60 kcal mol^−1^, approaching the measured penalty (+1.52 kcal mol^−1^, diamond; positive values indicate weaker binding). Before prediction, an independent script verified the masked site identity and local heavy-atom geometry against the source structure and confirmed that the SEAMS input matched the frozen record. Each record retains coordinate provenance (*π*), enabling structural rationales to be checked directly against the reference coordinates. **(B)** Fixed-coordinate compilation across macromolecular interfaces. Site burial (Δ*A_i_*) quantifies solvent-accessible surface shielded by the partner, and partner contacts are reclassified after side-chain projection. Stacked bars count heavy-atom pairs within 4.5 Å partitioned into base, sugar, and phosphate atoms for DNA–Hoechst 33258 (1DNH) and RNA–theophylline (8D28). Supplementary Fig. R1.S3 shows the electrostatic potential of the DNA groove. Across 3,945 protein variants, the base record (B) and the longer L5, L10 and L20 formats averaged 234, 356, 492 and 748 tokens, respectively. The percentages use the interacting chains’ PDB ATOM text as denominator. Supplementary Table R1.1 shows a separate single-substitution token calculation. **(C)** Task-adaptive compilation across binding affinity, substrate-resolved enzyme catalysis, and downstream molecular dynamics. In SbCAD4 Leu119Trp, the compiled pocket record pairs the +61.1 Å^3^ side-chain volume increase with 18.5% wild-type site exposure and 5.6 Å proximity to docked sinapaldehyde (wild-type and mutant *k*_cat_: 12.54 and 3.32 s^−1^). In adaptive molecular dynamics of 2SNI, two SEAMS-exported heavy-atom distances (CI2 Met59 O to subtilisin Asn155 ND2 and Ser221 N) define a 0.25 × 0.25 Å^2^ grid; endpoint 4, occupying the least-visited bin (65 visits through round 2), seeds the next 5 ns segment.

Given a reference complex *X* and a proposed edit *m* at site *i*, a fixed rule set *κ* compiles a five-field record,

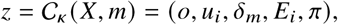

combining the interacting chain overview (*o*), binding-induced burial of solvent-accessible surface area 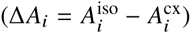 and local packing (*u_i_*), tabulated changes in side-chain charge, volume, and hydropathy (*δ_m_*), typed contacts drawn from the eight nearest residue neighbors ranked by minimum heavy-atom distance *d_ij_* = min*_a_*_∈_*_i,b_*_∈_ *_j_* ‖**x***_a_* − **x***_b_*‖_2_ (*E_i_*), and coordinate provenance (*π*) recording deposited residue numbering and exact distances (Fig. 1B; Computational Methods). Projecting the replacement side chain onto the reference backbone and shared side-chain atoms classifies every local contact as retained, reclassified, or lost.

Three properties make this representation effective across biomolecular modalities and workflows. First, preserving heavy-atom identities retains chemical specificity that distance cutoffs alone lose. Within 4.5 Å, 68% of ligand–nucleotide heavy-atom pairs between Hoechst 33258 and the DNA minor groove involve sugar atoms (196/288 pairs, PDB 1DNH), whereas 90% of pairs between theophylline and its RNA aptamer involve nucleobases (173/193 pairs, PDB 8D28; Fig. 1B and Supplementary Figs. R1.S2–R1.S3). Second, across 3,945 single substitutions, the base record (B) and three longer formats (L5, L10 and L20) averaged 234, 356, 492 and 748 tokens, respectively. These lengths correspond to 0.14%, 0.22%, 0.30% and 0.45% of the token count of the interacting chains’ PDB ATOM records (Fig. 1B). Supplementary Table R1.1 gives a worked token count for a single hormone–receptor substitution. Third, retaining exact coordinate provenance (*π*) links every chemical assignment directly to deposited coordinates, allowing downstream statements to be audited and enabling the same explicit heavy-atom pairs to be tracked during molecular dynamics (Fig. 1C).

To test how precompiled contacts alter a single zero-shot prediction with identifiers masked, we asked Claude Opus 5.5 (claude-opus-5-5) to estimate the binding penalty of an arginine-to-alanine substitution at a growth hormone–receptor interface (Fig. 1A). Given only the masked site and substitution, the model predicted +0.90 kcal mol^−1^ (mean of three calls, experimental value withheld). Appending the SEAMS record specified that the site buries 29.5 Å^2^ upon binding and that the arginine guanidinium group lies 3.19 Å from an aspartate carboxylate and 2.65 Å from a threonine hydroxyl, giving a candidate salt bridge and hydrogen bond, both lost upon projection to alanine. With this record, the mean prediction rose to +1.60 kcal mol^−1^, close to the measured +1.52 kcal mol^−1^. Together, these results show that SEAMS compresses three-dimensional interfaces into an auditable chemical input; we next evaluated its quantitative impact across large-scale binding benchmarks.

### SEAMS improves zero-shot binding prediction and separates structural reasoning from identifier recall

We evaluated whether precompiling interface chemistry improves zero-shot prediction of mutational binding free-energy changes without relying on memorized complex identities. Across 3,945 single amino-acid substitutions drawn from 125 sequence clusters in SKEMPI 2.0 [27], we compared four input representations against experimental ΔΔ*G* = *RT* ln(*K*_D,mut_/*K*_D,WT_), where positive values denote weaker binding (Fig. 2A). To prevent identifier lookup, PDB codes, chain labels, and residue numbers were remapped, atomic coordinates received a rigid-body rotation and translation, and an independent auditing agent monitored reasoning traces in real time for recovered identifiers or constraint violations.

**Figure 2.**
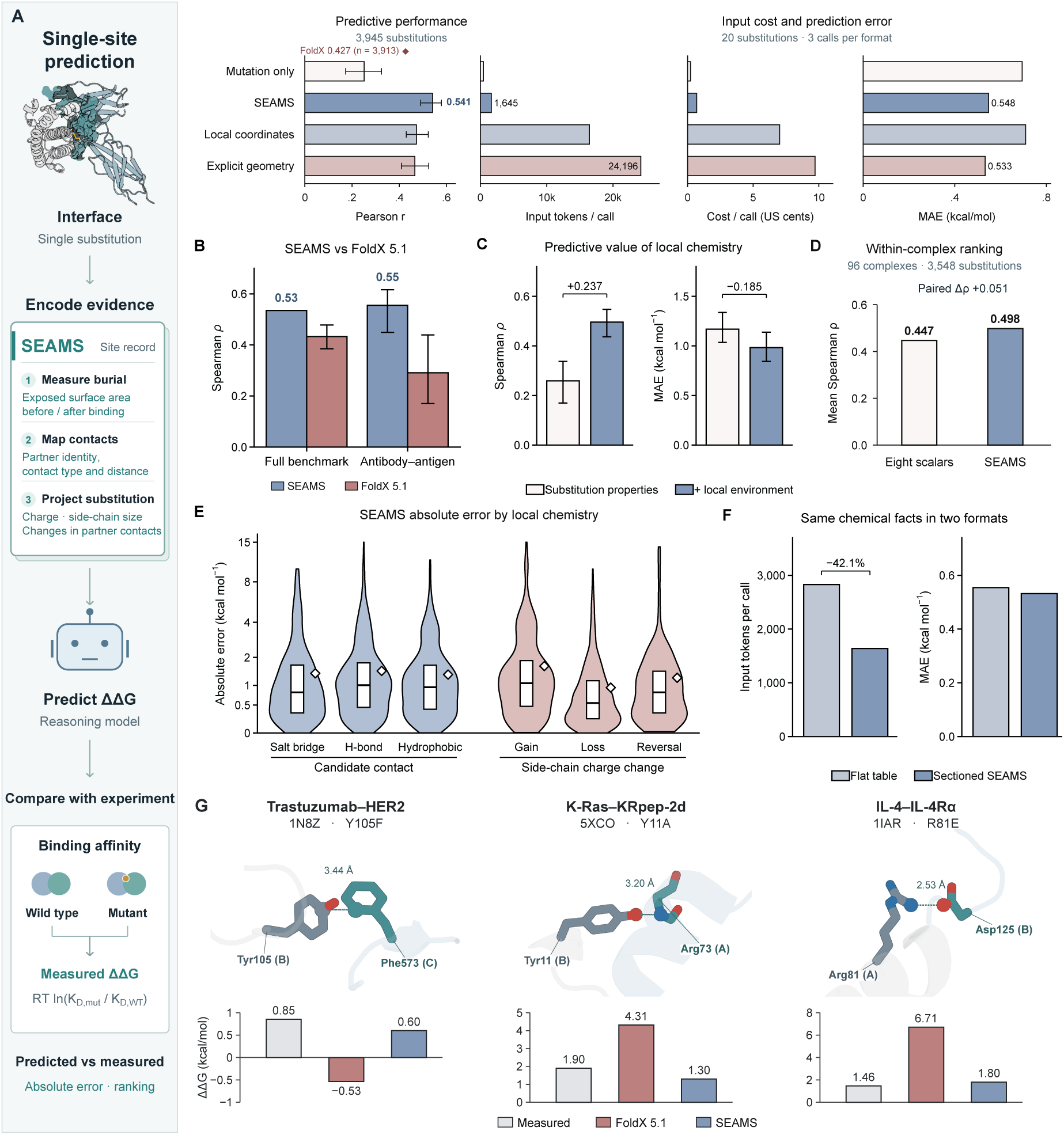
SEAMS improves zero-shot single-substitution binding prediction. **(A)** Pooled Pearson correlations across 3,945 identifier-masked single substitutions (125 sequence clusters), alongside token counts, API cost, and MAE from a 20-variant cost study (three calls per format). **(B)** Pooled Spearman *ρ* comparing SEAMS L20 and FoldX across the full benchmark and antibody–antigen subset (exact values appear in Table 1 and Supplementary Table R2.1). **(C)** Out-of-cluster gradient-boosted regression across five sequence-cluster folds (4,191 variants) using substitution properties alone versus plus SEAMS local-environment features. **(D)** Equal-weighted mean within-complex Spearman *ρ* comparing eight scalar descriptors with partner-resolved SEAMS across 96 complexes (3,548 variants). **(E)** SEAMS absolute errors across 4,191 variants grouped by reference contact class and charge change (boxes: IQR; lines: medians; diamonds: means). **(F)** Prompt tokens and MAE across 20 variants comparing flat-table versus sectioned serialization of identical annotations. **(G)** Crystal heavy-atom contacts, measured ΔΔ*G*, published FoldX estimates, and SEAMS-guided Opus predictions across three interfaces (seven additional cases appear in Supplementary Figs. R2.S2–R2.S3).

**Table 1:** Quantitative summary of SEAMS benchmarks, physical boundaries, and agent scaling. Primary controlled evaluations across Figs. 2–5 and the Supporting Information (positive binding ΔΔ*G* denotes weaker binding).

| **Regime** | **Benchmark (*n*)** | **Control / Baseline** | **With SEAMS** | **Key Gain or Boundary** |
|---|---|---|---|---|
| **Single-site binding** (Fig. 2A,B) | SKEMPI 2.0 masked (3,945; 125 clusters) | Mut-only *r* = 0.251; coords 0.473; geom. table 0.466; FoldX 0.427 (*n* = 3,913) | Sonnet 5.5 *r* = 0.541; GPT-5.6 Sol *r* = 0.430 (vs. 0.203); Ab–Ag *ρ* = 0.555 (FoldX 0.291) | Δ*r* = +0.290; 14.7× fewer tokens (20-var. pilot); Ab–Ag Δ*ρ* = +0.264 |
| **Memorization control** (Supplementary Table R2.2) | Visible vs. masked IDs (3,945; 125 clusters) | Visible−masked (mut-only): Sonnet 5.5 +0.335; GPT-5.6 Sol +0.310 | Visible−masked (SEAMS): Sonnet 5.5 +0.182; GPT-5.6 Sol +0.002 | Separates physics from recall; GPT-5.6 Sol invariant to PDB IDs |
| **Scalar & ML ablations** (Fig. 2C,D) | 96 complexes (3,548); 5-fold GBDT (4,191) | Eight scalars *ρ* = 0.447; GBDT mut-only *ρ* = 0.259, MAE 1.169 | SEAMS within-complex *ρ* = 0.498; GBDT + SEAMS *ρ* = 0.496, MAE 0.984 | Paired within-complex Δ*ρ* = +0.051; model-independent signal |
| **Double-mutant cycles** (Fig. 3, Supplementary Table R3.2) | 34 audited cycles (9 clusters; 678 calls) | Total MAE 1.331; *ρ* = 0.336; zero-coupling *ε* MAE 0.579 | Total MAE 1.147 (24/34 better); *ρ* = 0.605; *ε* MAE 0.761 (derived) / 0.694 (direct) | Composes for total ΔΔ*G* (−0.184); static limit on *ε* |
| **Enzyme catalysis** (Fig. 4, Supplementary Tables R4.1–R4.3) | SKiD (2,150; 392 enzymes, EC 1–6); 854 pairs | Minimal MAE 0.853; near-WT acc. 14.1%; pairs 36.4%; > 2× recall 0.9% | MAE 0.792 (0.723/enzyme); near-WT acc. 41.9%; pairs 41.0%; > 2× recall 0.9% | 3.0× near-WT gain; substrate-specific drop −0.056/enzyme; > 2× limit |
| **Interactive queries & small pools** (Fig. 5A, Supplementary Table R5.6) | 117 single variants; 10-var. batch (10 pairs); *N* = 5–20 pools | 1.513 queries/var. (90.4% site lookups); 16.33 s; \$0.101/list (*N* = 10) | 0.766 queries/var. (MAE 0.838); 10.02 s; \$0.076/list (*N* = 10) | −49.3% queries; 1.63× faster; cheaper for *N* ≤ 20 |
| **AlphaFold 3 PDZ libraries** (Fig. 5B, Supplementary Tables R5.1–R5.5) | 5 interfaces ×80 variants (15 paired runs, MoCHI ref.) | Mean list *ρ* = 0.267 (0.399, 0.112, 0.417, 0.265, 0.143); 32 calls; \$0.157/list | Mean list *ρ* = 0.354 (0.398, 0.235, 0.479, 0.286, 0.369); 0 calls; \$0.569/list | Four gains; one change of −0.001; top-pick gap 0.83 → 0.66; motivates 2-stage triage |
| **Blind pose triage** (Fig. 5C,D) | SPOP–BRD3, RNase A–VHH (5 pairs); DNA/RNA (*n* = 1) | *F*<sub>nat</sub>: 66.95% / 65.87%; nucleic latency 18.93 / 33.58 s | *F*<sub>nat</sub>: 86.59% / 87.02%; identical pose in 7.66 / 11.80 s | +19.64 / +21.15 pp native contacts; 2.5–2.9× faster |
| **Proof-of-concept MD** (Fig. 5E,F, Supplementary Table R5.7) | 3IVB (3 pairs, 20 ns); 2SNI (1 pair, 20 ns adaptive/cont.) | 3IVB occupancy 77.47%; 2SNI: 17 bins (adaptive), 18 (continuous) | 3IVB occupancy 88.47%; 2SNI: 18 bins (adaptive), 16 (continuous) | Contact-guided restarts; 16–18 bins at 20 ns over four trajectories |

Among all representations tested, SEAMS agreed most closely with experiment and surpassed an established empirical force field without model retraining (Fig. 2A and Table 1). On masked Claude Sonnet 5.5 prompts, adding SEAMS L20 more than doubled Pearson correlation relative to mutation labels alone (*r* = 0.251 to 0.541, Δ*r* = +0.290), outperforming local atomic coordinates (*r* = 0.473), an explicit inter-residue distance–orientation table (*r* = 0.466), and FoldX (version 5.1) [16] (*r* = 0.427, *n* = 3, 913). In a paired study of 20 variants scored three times per format, the explicit geometry table required 14.7 times as many input tokens as SEAMS (24,196 versus 1,645 per call). The respective mean absolute errors were 0.533 and 0.548 kcal mol^−1^, a difference too small to resolve in this pilot (Fig. 2A). Organizing identical annotations into site-by-partner sections shortened prompts by 42.1% relative to a flat table (Fig. 2F). The gain generalized across model families, more than doubling masked correlation on GPT-5.6 Sol as well (*r* = 0.203 to 0.430, Δ*r* = +0.227).

Pairing visible and masked identifiers across the exact same 3,945 variants in an independent paired control run demonstrated that SEAMS provides structural generalization rather than complex recall (Table 1 and Supplementary Table R2.2). When deposited PDB codes and residue numbers remained visible, mutation-only correlation increased by Δ*r* = +0.335 on Claude Sonnet 5.5 and +0.310 on GPT-5.6 Sol through memorization of known complexes; in that visible setting, adding SEAMS yielded minimal gain on Claude Sonnet 5.5 (+0.046) and reduced correlation on GPT-5.6 Sol (−0.142). Once identifiers were masked, matching the setting of unseen or engineered interfaces, sequence-only performance fell sharply, whereas SEAMS delivered consistent gains across both models (+0.200 on Claude Sonnet 5.5 and +0.166 on GPT-5.6 Sol). These gains use the masked predictions from the paired control experiment. The primary L20 benchmark on the same variants gave +0.290 and +0.227, respectively. On GPT-5.6 Sol, predictions using SEAMS were virtually invariant to whether PDB identifiers were visible or hidden (Δ*r* = +0.002), confirming direct reliance on the compiled contact evidence.

Rank-based benchmarks and supervised ablations confirmed that these improvements derive from compiled interface chemistry rather than prompt formatting or scalar summaries alone. In pooled Spearman rankings, SEAMS L20 outperformed FoldX across the full benchmark (*ρ* = 0.535 versus 0.433) and nearly doubled FoldX accuracy at antibody–antigen interfaces (*ρ* = 0.555 versus 0.291; Fig. 2B and Supplementary Table R2.1). Outside the LLM setting, supplying the same compiled features to a gradient-boosted regressor across five held-out sequence-cluster folds (4,191 variants) raised Spearman *ρ* from 0.259 to 0.496 and lowered MAE from 1.169 to 0.984 kcal mol^−1^ (Fig. 2C), confirming that the extracted features carry model-independent predictive information. Within 96 individual complexes containing at least 10 paired variants (3,548 variants total), partner-resolved SEAMS records ranked substitutions more accurately than eight scalar interface descriptors (mean within-complex *ρ* = 0.498 versus 0.447; Fig. 2D).

Three crystal interfaces illustrate how partner-resolved burial and contact geometry avoid empirical sign reversals and extreme over-penalties (Fig. 2G). At the trastuzumab–HER2 interface (1N8Z), Tyr105Phe removes an intrachain hydroxyl while retaining the aromatic ring packed against HER2 Phe573; SEAMS predicted +0.60 kcal mol^−1^ near the measured +0.85 kcal mol^−1^, whereas FoldX inverted the sign (−0.53 kcal mol^−1^) [22, 30]. For K-Ras–KRpep-2d (5XCO, Tyr11Ala), SEAMS came within 0.60 kcal mol^−1^ of experiment (+1.30 versus +1.90), whereas FoldX overestimated the penalty by 2.41 kcal mol^−1^. At the solvent-exposed rim of IL-4–IL-4R*α* (1IAR, Arg81Glu), the measured penalty was +1.46 kcal mol^−1^, compared with +1.80 for SEAMS and +6.71 for FoldX [22, 31, 32]. A separate charge-reversal example at the V-1–capping protein interface appears in Supplementary Fig. R2.S1. Stratifying absolute errors across 4,191 variants also identified a clear limit of static projection (Fig. 2E): introducing a charged side chain incurred systematically higher errors than removing one, because fixed wild-type coordinates locate pre-existing ion pairs but cannot model side-chain reorientation or solvent recruitment. Together, these results show that compiled interface chemistry strongly improves zero-shot binding prediction across LLM families while isolating structural reasoning from identifier memorization.

### Double-mutant cycles test additive composability and define the static limit of inter-site coupling

Protein engineering frequently combines substitutions across multiple positions, providing a direct test of whether per-site SEAMS records compose accurately to predict total double-mutant penalties (ΔΔ*G_AB_*) and where static wild-type coordinates break down when edited sites interact. We assembled 34 complete thermodynamic double-mutant cycles spanning nine sequence clusters in SKEMPI 2.0 [27], each reporting experimental affinities for the double mutant and both single mutants against a common reference (Fig. 3A). Both arms evaluated claude-opus-5-5 on identical sequences, masked identifiers, and assay conditions across 678 individually hash-audited calls, differing only in whether the multi-site SEAMS contact record was appended.

**Figure 3.**
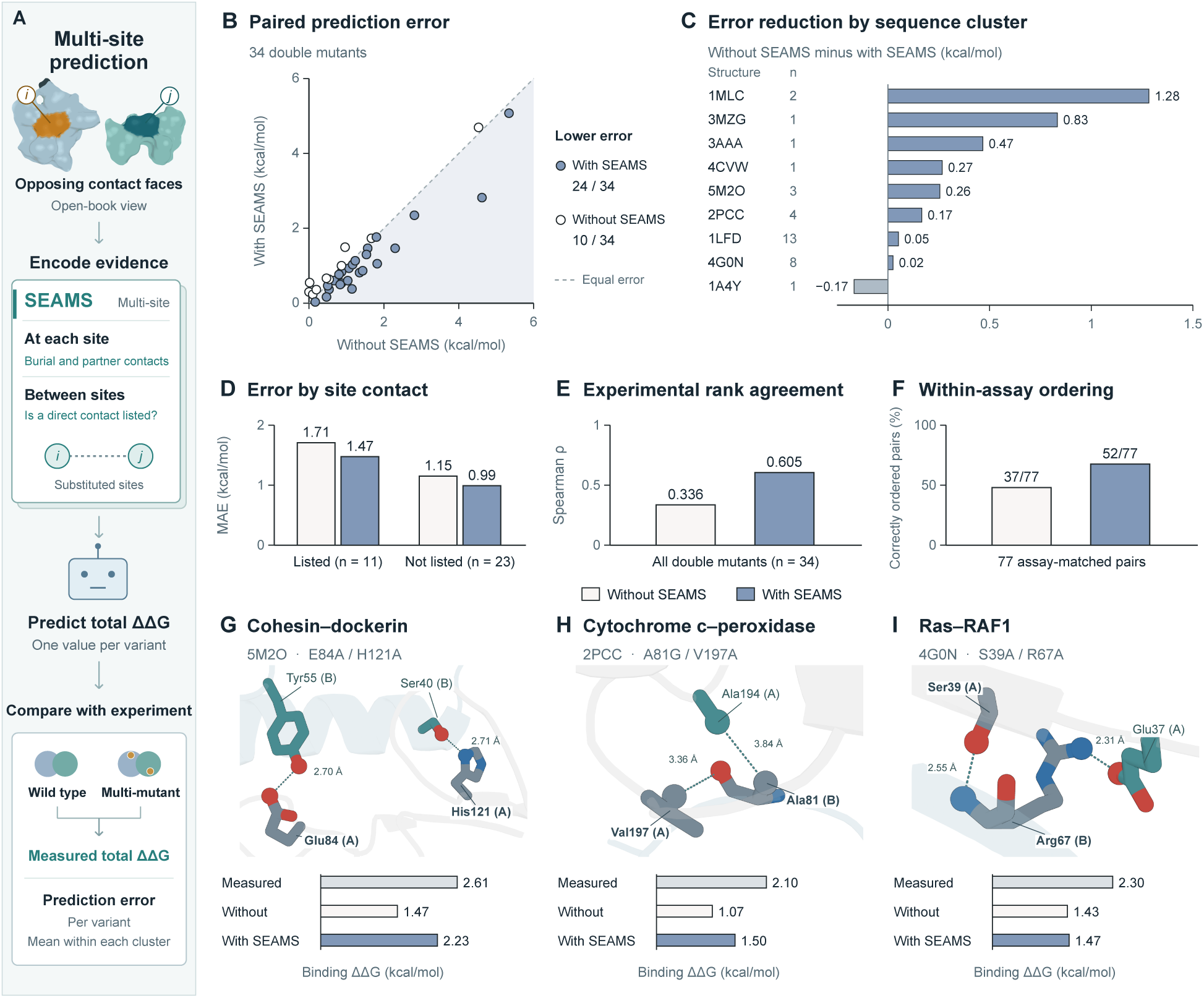
Double-mutant binding penalties and the static limit of inter-site coupling. **(A)** Opposing interface faces of 2PCC illustrating the two-site context in a multi-site SEAMS record. **(B)** Paired absolute errors across 34 double mutants (mean of three calls per variant); filled blue circles mark lower error with SEAMS (24/34). **(C)** MAE reduction across all nine sequence clusters, labeled by the PDB entry used for the measured cycles in each cluster and by cycle count. **(D)** Total-penalty MAE stratified by whether either substituted site appeared among the other’s eight closest contacts. **(E)** Pooled Spearman *ρ* across all 34 double mutants. **(F)** Correctly ordered pairs among 77 strictly assay-matched double-mutant comparisons (tied predictions counted as incorrect). **(G–I)** Reference geometries, measured total binding ΔΔ*G*, and paired predictions for 5M2O, 2PCC, and 4G0N (coupling evaluations appear in Table 1 and Supplementary Table R3.2).

SEAMS consistently improved total binding-penalty predictions across the double-mutant cycles (Fig. 3B–F and Table 1). Appending compiled contact records lowered absolute error on 24 of 34 double mutants and improved eight of nine sequence clusters, reducing overall MAE from 1.331 to 1.147 kcal mol^−1^. Rank and linear agreement increased substantially: Spearman *ρ* rose from 0.336 to 0.605, Pearson *r* doubled from 0.333 to 0.661, and pairwise ordering across 77 strictly assay-matched comparisons increased from 37 to 52, driven by the 298 K Ras–RalGDS series (12/36 to 28/36; Fig. 3E,F).

Stratifying the 34 cycles by inter-site proximity revealed a systematic residual gap (Fig. 3D). SEAMS reduced MAE both when one substituted site appeared among the other’s eight closest contacts (1.71 to 1.47 kcal mol^−1^, *n* = 11) and when the two sites were separated (1.15 to 0.99 kcal mol^−1^, *n* = 23). Across both arms, however, directly contacting pairs remained roughly 0.5 kcal mol^−1^ harder to predict than non-contacting pairs.

Isolating the nonadditive coupling energy between sites,

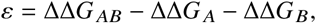

clarified the origin of this residual error (Table 1 and Supplementary Table R3.2). The purely additive baseline (*ε* = 0) achieved the lowest coupling MAE (0.579 kcal mol^−1^), outperforming both cycle-derived predictions (0.725 kcal mol^−1^ without SEAMS; 0.761 kcal mol^−1^ with SEAMS) and direct coupling queries (0.670 and 0.694 kcal mol^−1^). Although SEAMS recovered part of the measured nonadditivity in specific direct contacts, such as capturing 52% of the −0.90 kcal mol^−1^ coupling in Ras Gln25Ala/RalGDS Asn29Ala (Supplementary Table R3.1), fixed wild-type coordinates cannot systematically predict how an interface backbone and surrounding solvent rearrange once the first substitution is introduced.

Three crystal complexes illustrate this transition from additive contact loss to coupled structural remodeling (Fig. 3G–I). In cohesin–dockerin (5M2O), Glu84 and His121 contact separate dockerin hydroxyls (Tyr55 at 2.70 Å and Ser40 at 2.71 Å); SEAMS captured both disrupted contacts and raised the predicted penalty from 1.47 to 2.23 kcal mol^−1^, close to the measured 2.61 kcal mol^−1^ (*ε* = +0.98 kcal mol^−1^). In cytochrome *c*–peroxidase (2PCC), Ala81Gly and Val197Ala remove apolar packing across the same interface region while Ala81Gly retains the backbone carbonyl facing Val197; despite negative coupling (*ε* = −1.90 kcal mol^−1^), SEAMS shifted the total prediction closer to the measured 2.10 kcal mol^−1^ (1.07 to 1.50 kcal mol^−1^). In the Ras–RAF1 polar network (4G0N), where RAF1 Arg67 contacts Ras Glu37 via its side chain (2.31 Å) and Ser39 via its backbone amide (2.55 Å), static projection retains the backbone amide and underestimates the combined destabilization of the polar network, shifting the prediction only from 1.43 to 1.47 kcal mol^−1^ against 2.30 kcal mol^−1^ measured. Together, these double-mutant analyses establish that per-site SEAMS records compose reliably to sum first-order interfacial losses, whereas nonadditive coupling marks the boundary where conformational ensembles are required.

### Active-site compilation corrects deleterious bias and resolves substrate selectivity in enzyme catalysis

Enzyme catalysis tests an orthogonal dimension of interface chemistry: holding a mutant enzyme fixed while varying the substrate. Supervised *k*_cat_ regressors generalize poorly to unseen mutations [24], whereas enzyme-only zero-shot models assign identical scores to every substrate tested against a given mutant. To evaluate whether interface compilation resolves substrate-dependent turnover without retraining, we compiled dedicated pocket–substrate SEAMS records encoding substrate functional groups, active-site contacts, site–substrate distances, and cofactor geometry across 2,150 kinetic records spanning 392 enzymes across Enzyme Commission classes EC 1–6 in SKiD [28] (Fig. 4A).

**Figure 4.**
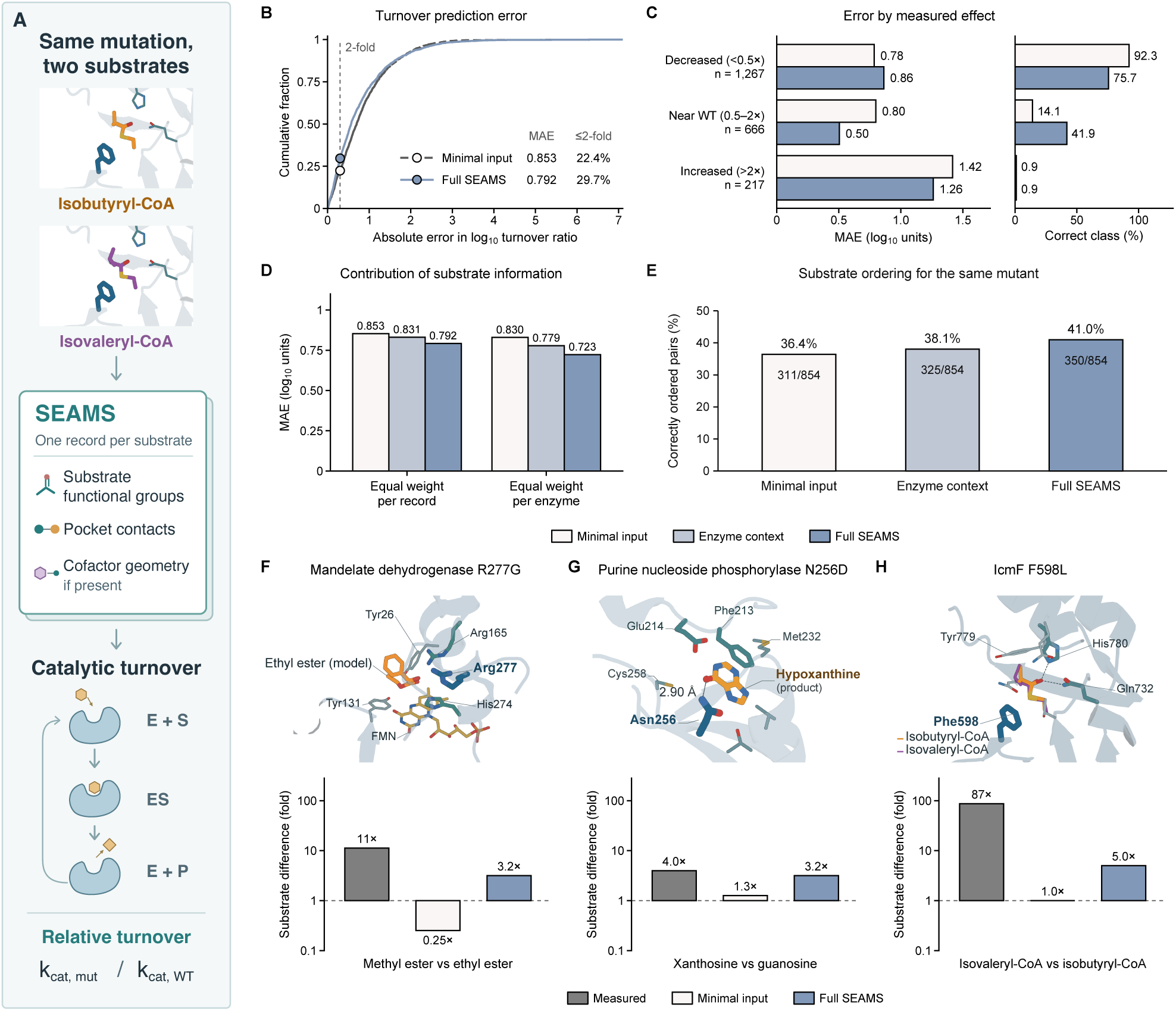
Active-site compilation resolves substrate-dependent enzyme turnover. **(A)** Aligned wild-type IcmF structures (5CJT, 5CJV) showing two acyl substrates in one pocket; SEAMS compiles a dedicated pocket–substrate record per substrate to predict *k*_cat,mut_/*k*_cat,WT_. **(B)** Cumulative distribution of absolute log_10_ turnover error across 2,150 records (392 enzymes; dashed line marks twofold error). **(C)** MAE and accuracy stratified by measured effect class (< 0.5×, 0.5–2×, and > 2×). **(D)** Three-arm ablation across 2,144 shared records (391 enzymes) isolating enzyme context from substrate chemistry and pose geometry. **(E)** Pairwise substrate-ordering accuracy for the same mutant across 854 distinguishable pairs (136 enzymes; ties scored as incorrect). **(F–H)** Relative retained turnover ratios between substrate pairs (1 denotes identical mutational effect) for mandelate dehydrogenase R277G (6BFG), yeast purine nucleoside phosphorylase N256D (5IFK), and IcmF F598L (5CJT/5CJV; modeled template 4XC8).

Relative to minimal input naming the substitution, enzyme class, and substrate, SEAMS raised predictions within twofold of experiment from 22.4% to 29.7% and reduced overall MAE from 0.853 to 0.792 log_10_ units (Fig. 4B and Table 1). Stratifying errors by measured effect class showed where this improvement arises (Fig. 4C). Without pocket geometry, the frozen model predicted severe loss of activity for nearly every substitution, reaching 92.3% recall on strongly deleterious variants (< 0.5×, *n* = 1, 267) only by misclassifying 85.9% of viable near-wild-type enzyme–substrate pairs (0.5–2×, *n* = 666; 14.1% accuracy). Supplying pocket–substrate geometry corrected this deleterious bias, nearly tripling accuracy on near-wild-type pairs to 41.9% (reducing MAE from 0.80 to 0.50 log_10_ units) while maintaining 75.7% deleterious recall (Supplementary Table R4.1).

Two controlled comparisons holding enzyme class, substitution, and substrate name constant separated substrate-specific geometry from mutation localization or shrinkage toward wild-type turnover (Fig. 4D,E). Across 2,144 shared records (391 enzymes), adding enzyme pocket context alone reduced per-enzyme MAE from 0.830 to 0.779, and adding substrate chemistry and binding-pose geometry produced a second, independent reduction to 0.723 (record-weighted MAE falling from 0.853 to 0.831 to 0.792; Supplementary Table R4.2). Across 854 distinguishable pairs measuring the same mutant on two different substrates (136 enzymes), full SEAMS increased correct orderings from 311 to 350 (36.4% to 41.0%). Predicted ties fell from 264 to 228 and reversals from 279 to 276 (Supplementary Table R4.3).

Three active-site systems illustrate this discrimination down to a single methylene or functional group (Fig. 4F–H). In mandelate dehydrogenase R277G, adding one ester methylene adjacent to FMN reduced retained turnover 11-fold (1.66% on methyl mandelate versus 0.15% on the ethyl ester) [33]; the baseline reversed the two substrates (0.25-fold), whereas SEAMS restored the experimental order with a 3.2-fold contrast. In yeast purine nucleoside phosphorylase N256D, where Asn256 lies within the purine-recognition pocket (2.90 Å from the bound hypoxanthine O6 in 5IFK), replacing the C2 carbonyl of xanthosine with the amino group of guanosine shifted relative turnover 4.0-fold [34], and SEAMS widened predicted selectivity from 1.3-fold to 3.2-fold. In the vitamin B_12_–dependent mutase IcmF F598L, adding one acyl methylene adjacent to Phe598 switched the substitution from severe loss on isobutyryl-CoA (2.62% of wild type) to enhancement on isovaleryl-CoA (2.27-fold, an 87-fold contrast) [35, 36]; the baseline assigned identical losses to both substrates (1.0-fold), whereas SEAMS separated the opposite directions with a 5.0-fold contrast.

As in binding, static ground-state poses reached a clear physical boundary on strongly rate-enhancing variants (> 2×, *n* = 217): although MAE decreased from 1.42 to 1.26 log_10_ units, recall remained 0.9% (2/217) in both arms because catalytic acceleration depends on transition-state stabilization, cofactor chemistry, and product release beyond ground-state geometry. Together, these results show that substrate-resolved SEAMS records preserve viable variants and resolve active-site selectivity zero-shot ahead of transition-state modeling or experimental screening.

### Precompiled interface records improve agent efficiency, blind pose selection, and downstream dynamics

In tool-using scientific agents, structural representation governs both predictive accuracy and how an agent spends its query budget. We examined how moving interfacial geometry from iterative runtime tool calls into precompiled SEAMS records affects interactive query efficiency, variant library ranking on AlphaFold 3 structures, blind pose selection, and proof-of-concept molecular dynamics (Fig. 5 and Table 1).

**Figure 5.**
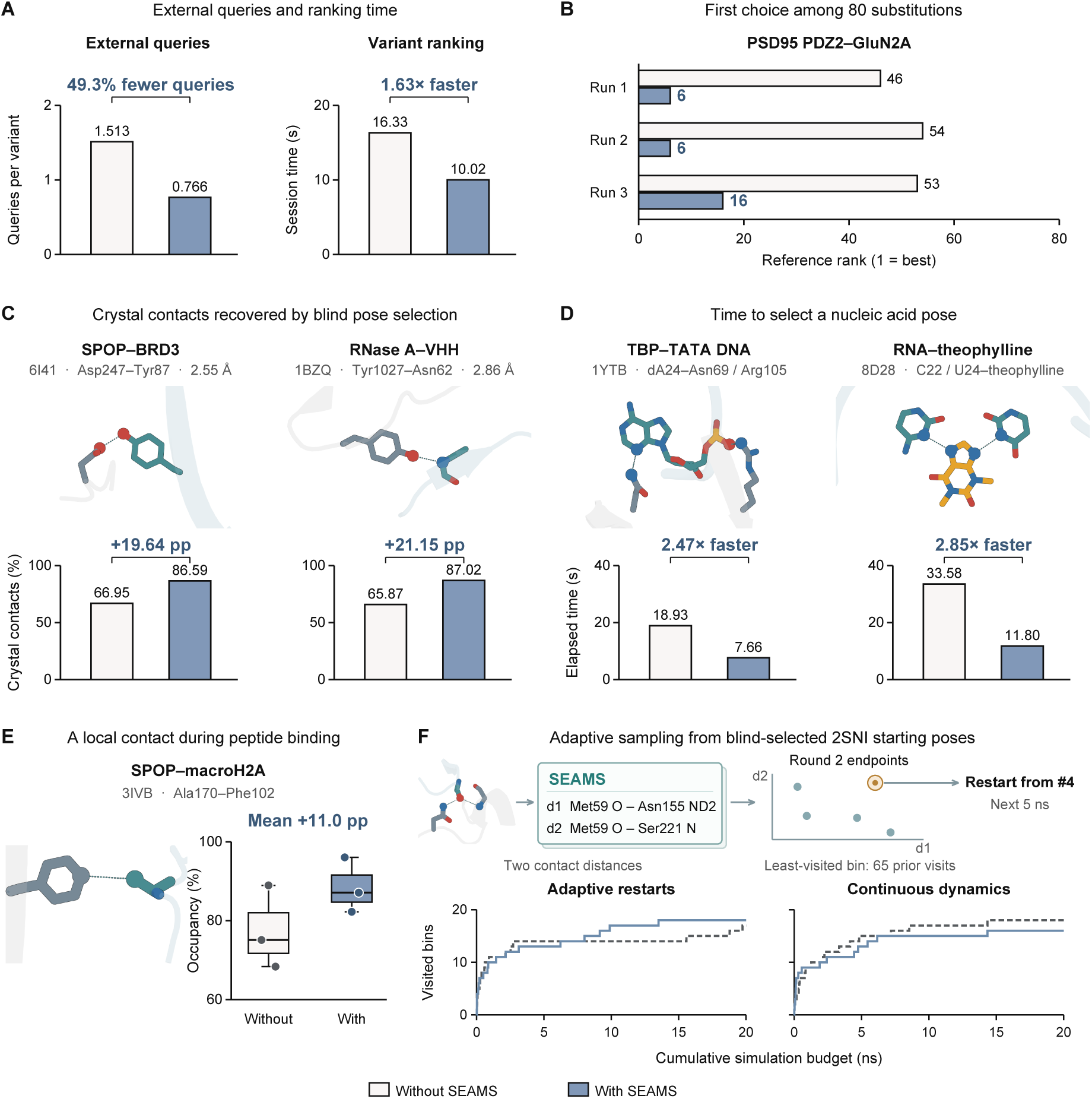
Precompiled interface records in agent workflows, blind pose selection, and proof-of-concept dynamics. **(A)** External tool queries per single variant (*n* = 117 paired variants) and batch-ranking latency (*n* = 10 paired sessions, 10 candidates per batch). **(B)** Reference rank of the agent’s top pick among 80 AlphaFold 3–modeled PSD95 PDZ2–GluN2A variants across three paired sessions (rank 1 is optimal; full-list Spearman *ρ* across all five PDZ pools rises from 0.267 to 0.354 in Table 1 and Supplementary Table R5.1). **(C)** Native heavy-atom crystal contact recovery (*F*_nat_ within 4.5 Å) across five paired blind pose selections per protein interface. **(D)** Single paired cross-modal decision latency (*n* = 1 per complex; identical pose selected in both arms). **(E)** Proof-of-concept 20 ns conventional MD on 3IVB: Ala170 C*β*–Phe102 ring contact occupancy across three trajectory pairs (boxes: IQR; lines: medians; whiskers: range). **(F)** Proof-of-concept adaptive MD on 2SNI using two SEAMS-exported atom distances on a 0.25 × 0.25 Å^2^ grid; the schematic shows the round-2 restart. Curves give the cumulative number of distinct bins visited from the control start (gray dashed) and the SEAMS-selected start (blue) under adaptive and continuous propagation. Each curve is one trajectory (Supplementary Fig. R5.S1 and Supplementary Table R5.7).

In tool-enabled single-variant sessions, 90.4% of external tool calls issued by the control agent (483 of 534 calls) requested local site annotations. Providing those annotations upfront cut external queries by 49.3% across 117 paired variants (1.513 to 0.766 per variant). Mean absolute errors across the three input conditions ranged from 0.838 to 0.840 kcal mol^−1^. Ranking a batch of ten candidates took 10.02 s with SEAMS and 16.33 s with the control input (1.63-fold faster; Fig. 5A). SEAMS also reduced per-list API cost across pools of 5–20 variants (Supplementary Table R5.6). On larger, newly published libraries modeled with AlphaFold 3 (five PDZ–peptide interfaces of 80 variants each, evaluated against 2026 MoCHI AbundancePCA/BindingPCA free energies [29]), upfront SEAMS eliminated mid-session tool calls (0 versus 32) and raised mean full-list Spearman *ρ* from 0.267 to 0.354. The largest changes occurred for GluN2A (0.143 to 0.369), DAP-1 (0.112 to 0.235) and UHMK1 (0.417 to 0.479). For the two CRIPT complexes, *ρ* rose from 0.265 to 0.286 with PSD95 PDZ2 and changed from 0.399 to 0.398 with ERBIN PDZ1 (Table 1 and Supplementary Tables R5.1–R5.2). Equal-weighted top-pick gap narrowed from 0.83 to 0.66 kcal mol^−1^, with the largest shift on PSD95 PDZ2–GluN2A (ranks 46th–54th to 6th–16th; Fig. 5B and Supplementary Table R5.5). Because the unassisted agent issued zero tool calls on three of the five 80-candidate pools, however, serializing all 80 candidates upfront incurred higher token cost than the zero-query baseline ($0.569 versus $0.157 per valid list; Supplementary Tables R5.3–R5.4). Upfront compilation thus lowers both latency and cost up to approximately 20 candidates, whereas larger libraries motivate a two-stage pipeline combining a zero-token SEAMS regressor (Fig. 2C) with agent reranking of top subsets.

Precompiled contacts also improved blind selection among modeled three-dimensional poses with crystal references withheld (Fig. 5C,D). Across five paired selections per protein interface, poses chosen with SEAMS recovered approximately 20 percentage points more native heavy-atom crystal contacts (*F*_nat_ within 4.5 Å), rising from 66.95% to 86.59% on SPOP–BRD3 (+19.64 pp) and from 65.87% to 87.02% on RNase A–VHH (+21.15 pp; Fig. 5C). In single paired cross-modal trials on TATA-binding protein–DNA (1YTB) and theophylline–RNA (8D28), both arms chose the identical pose, while precompiled records reduced decision latency 2.47-fold (18.93 to 7.66 s) and 2.85-fold (33.58 to 11.80 s; Fig. 5D).

The atom pairs recorded by SEAMS also define distances that can be followed through a trajectory (Fig. 5E,F). Across three paired 20 ns conventional trajectories of SPOP–macroH2A (3IVB), mean occupancy of the Ala170 C*β*–Phe102 ring contact was 77.47% from the control pose and 88.47% from the SEAMS-selected pose. The three paired occupancies were 75.10/96.05%, 88.95/82.25% and 68.35/87.10%, respectively (control/SEAMS). For subtilisin–CI2 (2SNI), the distances from CI2 Met59 O to subtilisin Asn155 ND2 and Ser221 N defined a grid with 0.25 Å spacing along each axis. At the end of each of the first three 5 ns rounds, the adaptive controller restarted from the candidate endpoint in the least-visited bin. After 20 ns, the four trajectories, one for each combination of starting pose and propagation protocol, had visited 16–18 bins (Table 1, Supplementary Fig. R5.S1 and Supplementary Table R5.7).

Together, these results demonstrate that precompiling interfacial chemistry halves redundant tool queries in interactive screening, improves full-list ranking across AlphaFold 3 variant libraries, raises native-contact recovery in blind pose selection, and provides explicit atomic coordinates for downstream dynamics.

## Discussion

Recent work on biomolecular reasoning with LLMs has primarily emphasized scaling model size, increasing test-time compute, or attaching external structure-query tools [7, 10, 25]. Our results across protein binding, enzyme catalysis, and interactive agent workflows identify an orthogonal axis: how three-dimensional atomic coordinates are compiled into structured chemical evidence strongly determines what a frozen language model or scientific agent can infer. Just as compact evolutionary and structural evidence scales zero-shot prediction on single-chain protein fitness [26], partner-resolved heavy-atom compilation provides a lightweight intermediate representation for multi-body interfaces. Compressing raw PDB coordinates 220- to 700-fold into under 0.5% of coordinate tokens enabled frozen LLMs to outperform local atomic coordinates, 15-fold longer geometry tables, and FoldX 5.1, nearly doubled FoldX rank accuracy on antibody–antigen interfaces, and decoupled prediction from complex-identity recall so that GPT-5.6 Sol became virtually invariant to PDB-ID masking (Δ*r* = +0.002; Table 1). Because the same compiled features also raised out-of-cluster gradient-boosted regression from *ρ* = 0.259 to 0.496, these gains reflect transferable interfacial physics rather than model-specific prompt tuning.

Evaluating a single heavy-atom compiler across binding and catalysis also defines a consistent physical boundary for static reference structures. Across three distinct benchmarks, static compilation performed well on first-order interfacial effects (disrupting pre-existing contacts, summing additive multi-site penalties, correcting deleterious bias on near-wild-type enzymes, and resolving single-group substrate clashes), while encountering the same second-order limit wherever reorganization dominates: introducing buried charges (Fig. 2E), estimating inter-site coupling *ε* (Fig. 3D), and detecting strongly rate-enhancing (> 2×) enzyme variants (Fig. 4C). All three failure modes involve conformational relaxation, solvent remodeling, or transition-state stabilization absent from a single wild-type crystal or docked pose [35, 37–41]. Extending SEAMS beyond static snapshots follows directly along two paths. For binding and multi-site mutations, compilation can expand from one crystal structure to a small conformational ensemble generated by local side-chain repacking [18, 37], short explicit-solvent relaxation, or multi-seed AlphaFold 3 runs [4], reporting contact occupancy and bridging water molecules across conformers. For catalysis, compilation can move from ground-state complexes to reaction intermediates or transition-state analogues, explicitly encoding distances between catalytic residues and the reaction center.

For multi-step scientific agents, our benchmarks clarify three practical system-design trade-offs. First, upfront compilation exhibits a clear pool-size cost crossover. Because 90.4% of runtime structural calls requested local site annotations, precompiled records simultaneously reduced external queries (−49.3%), session time (1.63×), and API spend across single-variant tasks and 5–20 candidate pools, while raising blind pose-selection recovery by approximately 20 percentage points. At 80 candidates, serializing every variant upfront still improved ranking across AlphaFold 3 libraries (mean *ρ* rising from 0.267 to 0.354) but increased token spend relative to zero-query baselines ($0.569 versus $0.157 per valid list). Large libraries spanning hundreds to thousands of variants therefore favor a two-stage workflow in which a lightweight SEAMS regressor triages candidates at negligible token cost before an LLM agent reranks the top 10–20 variants with full partner-resolved records. Second, deterministic compilation naturally incorporates structural uncertainty: for AlphaFold 3 complexes or independently docked poses, SEAMS can pair each contact with interfacial predicted aligned error (PAE), local pLDDT, or recurrence across candidate poses [4]. Third, exporting explicit heavy-atom pairs connects static reasoning directly to physical simulation, supplying candidate collective variables for adaptive sampling, umbrella sampling, or Markov state models [42], although rigorous assessment of sampling acceleration or free-energy profiles will require multi-replicate trajectories and appropriate reweighting.

Several limitations define clear next steps. Beyond single-site identifier controls, most evaluations relied on claude-opus-5-5 and compared primarily against FoldX 5.1; benchmarking open-weight and frontier LLMs alongside modern neural ΔΔ*G* predictors [22] and specialized kinetic models will better chart the accuracy–cost frontier. While coordinate provenance (*π*) makes every contact statement auditable against deposited coordinates, quantifying how automated verification reduces structural hallucinations in open-ended design remains a key next step. Together, our findings establish deterministic interface compilation as a compact, verifiable layer connecting atomic three-dimensional structures to zero-shot reasoning and autonomous biomolecular workflows.

## Computational Methods

### Compiling a SEAMS record

SEAMS takes as input a reference three-dimensional structure *X*, the chain groups defining the two binding partners, and a proposed substitution *m* = (*c*, *i*, *w*, *b*), where *c* identifies the chain, *i* the residue within that chain, and *w* and *b* the reference and replacement amino acids. Under the deterministic rule set *κ*, the compiled record for a protein substitution is

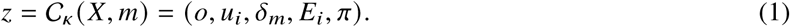

The five fields summarize the interface (*o*), local site environment (*u_i_*), side-chain property changes (*δ_m_*), partner-resolved heavy-atom contacts (*E_i_*), and coordinate provenance including source numbering and applied rules (*π*). Each displayed contact specifies the partner residue, minimum heavy-atom distance, assigned interaction class, and status after side-chain projection. In direct inference, the language model receives task instructions *I* and the serialized record *S*(*z*) in fixed field order; parsing its response yields the numerical estimate *ŷ* = Parse[LLM*_θ_* (*I*, *S*(*z*))]. Full compiler definitions, parameter-sensitivity checks (Table C2 in the Supplementary Information), and a theoretical note relating coarse-grained state descriptions to Fisher information appear in the Supporting Information.

### Local chemical environment and mutational coordinate projection

At fixed coordinates, we computed the solvent-accessible surface area of residue *i* in the intact complex 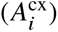 and after removing the opposite partner 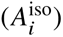 using the Shrake–Rupley algorithm [43] with a 1.4 Å probe and 100 surface points per atom. Binding-induced burial was 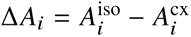, and normalization by reference residue maxima (Table C1 in the Supplementary Information) yielded relative exposures. For heavy-atom sets 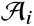 and 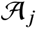 with coordinates **x**, the minimum interresidue distance and side-chain property shifts were

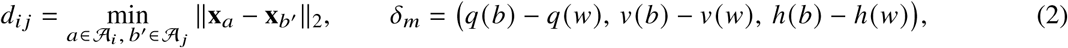

where *q*, *v*, and ℎ denote assigned side-chain charge, reference residue volume, and Kyte–Doolittle hydropathy [44], respectively (Table C1 in the Supplementary Information). Within 12 Å of the query site, we excluded the site itself and its immediate sequence neighbors on the same chain, ranked remaining residues by *d_ij_*, and passed the eight closest neighbors to a priority contact classifier (at most eight fully typed contacts per site in the detailed record, Table C2 in the Supplementary Information): disulfide, shared metal coordination, candidate salt bridge, aromatic interaction, candidate hydrogen bond, hydrophobic contact, and untyped close contact (unassigned pairs omitted). To project a substitution onto the reference coordinates, the site was relabeled as *b* while retaining observed backbone atoms and reference side-chain atoms whose names occur in *b*; re-evaluating the contact rules identified retained, reclassified, and lost contacts. Supplementary Fig. R1.S1 illustrates an atom-by-atom replay, including deposited-to-processed residue mapping.

### Binding affinity, identifier masking, and model inputs

Measured binding free-energy changes in SKEMPI 2.0 [27] were defined as ΔΔ*G* = *RT* ln(*K*_D,mut_/*K*_D,ref_) using the recorded assay temperature *T* and gas constant *R* (in kcal mol^−1^ K^−1^), with positive values denoting weaker binding. In the four-representation single-substitution benchmark (3,945 variants across 125 sequence clusters), prompts used permuted sample codes, remapped PDB and chain identifiers, and shifted residue numbering; coordinate inputs additionally received a rigid-body rotation and translation and were emitted in mapped residue order. Paired visible-versus-masked controls evaluated the exact same 3,945 variants with original versus remapped identifiers (Supplementary Table R2.2). During inference, an independent auditing agent monitored reasoning traces in real time for signs of identity recovery, label leakage, or constraint circumvention. In the four-representation single-substitution benchmark and paired visible-versus-masked controls (Fig. 2A and Supplementary Table R2.2), Claude and GPT denote Claude Sonnet 5.5 and GPT-5.6 Sol, respectively; direct evaluations with recorded model identifiers in Figs. 1A, 2D–G, and 3–5 used Claude Opus 5.5 (claude-opus-5-5, denoted Opus). For the separate input-cost comparison across 20 variants, three calls per variant and format were averaged; total request tokens include task instructions, and compression percentages in Fig. 1B use tokenized ATOM text of the two interacting chain groups as denominator.

For Fig. 2B, pooled Spearman correlations used all variants scored by each method (Supplementary Table R2.1). For supervised gradient-boosted regression (4,191 variants, Fig. 2C), five cross-validation folds separated sequence clusters so held-out clusters were evaluated strictly out of sample. For the comparison against eight scalar interface descriptors (Fig. 2D), Spearman correlations were computed within each of the 96 complexes containing ≥ 10 paired variants (3,548 variants total) and weighted equally across complexes. Of the 4,191 substitutions in 320 complexes with paired scalar and SEAMS predictions, 3,945 (313 complexes, 125 sequence clusters) also belonged to the four-representation benchmark. The size cutoff for within-complex ranking was applied independently to the 4,191 substitutions. Of the 3,548 retained, 3,340 also belonged to the four-representation benchmark.

For the double-mutant cycle benchmark (Fig. 3), we required experimental affinities for both single substitutions and their combination against a common reference, retaining 34 complete cycles (34 double and 45 distinct single substitutions) across nine sequence clusters. Prompts provided identical sequences, masked complex and chain identifiers, substitutions, and available assay metadata across arms, appending the multi-site SEAMS record only in the SEAMS arm. Experimental measurements were withheld from all requests, every prompt and response was matched by SHA-256 hash, and each reported prediction averaged three independent calls (claude-opus-5-5, medium effort, no tools). Coupling energy was computed as

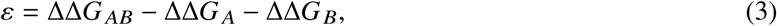

evaluated identically on experimental measurements and total-penalty predictions, alongside a separate query arm predicting *ε* directly and an additive baseline setting *ε* = 0 for every cycle. Complete cycle metadata and audit manifests appear in the Supporting Information.

### Substrate-specific enzyme turnover

For each enzyme–substrate pair *s* in SKiD [28], we evaluated *y_s_* = log_10_(*k*_cat,mut,*s*_/*k*_cat,WT,*s*_), using the arithmetic mean wild-type rate for each enzyme–substrate pair as primary reference and checking consistency against publication-, pH-, and temperature-matched wild-type values. The control used minimal input (substitution, enzyme class, and substrate name). Both other arms retained these fields; the enzyme-context arm added local pocket structure, and full SEAMS further appended substrate functional groups, cofactor context, and binding-pose geometry (treating docked substrate contacts as model-derived). The two-arm evaluation spanned 2,150 paired records (392 enzymes; Fig. 4B,C), and the three-arm ablation spanned 2,144 common records (391 enzymes; Fig. 4D,E). For the substrate-selectivity contrasts verified against primary kinetic tables (Fig. 4F–H), mutant and wild-type rates on each substrate defined the log ratio prior to taking between-substrate differences. Effect-class recall used all measured records in each stratum as denominator.

### Agent workflows and molecular dynamics

In the interactive query benchmark (117 paired single variants), both arms received identical numerical measurements while the SEAMS arm added precompiled chemical annotations; calls were averaged within variant before averaging across variants. The separate 10-candidate batch-timing benchmark retained 10 of 12 scheduled paired sessions across four complexes where both arms returned valid rankings. Across the five PDZ–peptide interfaces modeled with AlphaFold 3 by Martí-Aranda and Lehner [29], the agent (claude-opus-5-5) ranked identical 80-candidate pools in three fresh sessions per arm under matched candidate order, tool access, and response budgets, reserving MoCHI binding free-energy changes derived from AbundancePCA and BindingPCA assays strictly for evaluation. For a pool *P* with reference values *y _j_*, the top-pick gap *g* = *y*_*j*∗_ − min_*j*∈*P*_ *y*_*j*_ measured excess destabilization above the pool optimum; sessions were averaged within interface and weighted equally across the five interfaces.

Blind pose selection compared candidate poses from identical ensembles with crystal references withheld. For protein interfaces (five paired trials per system), native contact recovery was *F*_nat_ = |*C*_xtal_ ∩ *C*_pose_|/|*C*_xtal_| using a 4.5 Å heavy-atom cutoff in both crystal and selected structures. Nucleic-acid timing comparisons comprised one concurrent paired selection call each on 1YTB and 8D28. For proof-of-concept conventional dynamics of 3IVB, three paired 20 ns trajectories tracked the fraction of saved frames in which Ala170 C*β* lay within 4.5 Å of the nearest Phe102 ring carbon; AMBER simulation, equilibration, and alignment protocols [45–47] appear in the Supporting Information. For the proof-of-concept adaptive sampling case study on 2SNI, each of two paired starting poses seeded one 20 ns continuous trajectory and one 20 ns adaptive trajectory along coordinates *d*_1_ (CI2 Met59 O to subtilisin Asn155 ND2) and *d*_2_ (CI2 Met59 O to subtilisin Ser221 N). After each of the first three 5 ns adaptive rounds, the controller evaluated the five endpoints saved at 1 ns intervals and restarted the next 5 ns segment from the endpoint occupying the least-visited 0.25 × 0.25 Å^2^ bin accumulated in that arm (earliest endpoint breaking ties), counting all integration time spent across branches at 10 ps frame intervals.

## Data Availability

Reference structures are identified by their Protein Data Bank accession codes throughout the manuscript and Supporting Information. The binding, enzyme-turnover, and PDZ–peptide benchmarks use SKEMPI 2.0, SKiD, and the measurements of Martí-Aranda and Lehner, respectively [27–29]. The source package includes the masked-site and turnover examples (Fig. 1), single-substitution benchmark tables (Fig. 2), the double-mutant cycle table and request manifest (Fig. 3), substrate-ordering counts (Fig. 4E), and the underlying agent and molecular-dynamics measurements (Fig. 5A–F).

## Code Availability

Scripts for verifying structural contacts, auditing ranks, and reproducing Fig. 3 are provided in R3/Figure3_plot_sources.zip. The full SEAMS compiler implementation and benchmark reproduction codebase are currently being organized for public release and will be included in version 2 of this preprint.

## Supporting Information

Worked examples of interface compilation; compiler definitions, contact-assignment rules, and parameter-sensitivity checks; identifier-masking controls and evaluation protocols; supplementary binding, double-mutant cycle, and enzyme-turnover analyses; candidate-pool scaling and agent resource tables; molecular dynamics protocols and trajectory analyses; and theoretical motivation (PDF).

## Author Contributions

W.X. and Y.X. designed and implemented the SEAMS compiler, performed the binding, enzyme, agent, and molecular dynamics benchmarks, generated the figures, and drafted the manuscript. Z.G. contributed to structural data curation, simulation setup, and validation analyses. S.H. contributed to agent workflow evaluation, benchmark auditing, and software verification. Y.W., J.Z.H.Z., and Y.X. provided methodological guidance, supervised the project, and revised the manuscript. All authors reviewed and approved the final manuscript.

## Acknowledgments

Wei Xia, Zhenjia Gan and John Z. H. Zhang were supported by the National Natural Science Foundation of China (Grant Nos. 22333006 and 92270001), the Shanghai Municipal Science and Technology Commission (Grant No. 25DX2800500), and the Guangdong Provincial Pearl River Talent Program (Grant No. 2023ZT10L045). We gratefully acknowledge the high-performance computing resources provided by New York University and New York University Abu Dhabi. Wei Xia thanks Yingkai Zhang, Li Li, and Kent Kirshenbaum for their guidance.

