## Supporting Information for "SEAMS: Compiling atomic interface chemistry for zero-shot biomolecular reasoning and agent workflows"

[*]**Corresponding authors**

Yuanqing Wang: yqw@yqw.io

John Z. H. Zhang: jz2@nyu.edu

Yuzhi Xu: yzxu@cse.cuhk.edu.hk

### Contents



**Worked examples for Figure 1** **S3**
- DNA minor-groove electrostatic potential . . . S5

**Single-site binding effects** **S7**
- V-1 charge reversal . . . S8
- Paired requests and experimental labels for double-mutant cycles . . . S11
- A measured Ras–RalGDS double-mutant cycle . . . S14

**Enzyme turnover** **S15**
- Ordering substrate pairs . . . S16

**Batch prioritization and pose selection** **S17**
- Coverage of the 2SNI contact-distance grid . . . S20
- Reference coordinates, exposure and burial . . . S21
- Contact records and atom assignments . . . S22
- Substitution projection and residue properties . . . S23
- Sensitivity to compiler settings . . . S24
- Evaluation protocols and endpoints . . . S25
- Molecular dynamics of paired starting poses . . . S26
- Restricted free energy of a chemical description . . . S27
- Fisher information and the value of a query . . . S28
- Cutoff sensitivity and masked identifiers . . . S29

#### Supplementary Fig. R1.S1. Replaying a cysteine substitution at a protein interface

Figure 1A follows a masked Arg-to-Ala binding prediction. In the model prompts, the site was N:Arg339, and its partners across the interface were M:Asp488 and M:Thr492. The three control predictions were +1.0, +0.8 and +0.9 kcal $mol^{-1}$. All three predictions with SEAMS were +1.6 kcal $mol^{-1}$. The measured change was +1.5236 kcal $mol^{-1}$. Supplementary Fig. R1.S1 below uses a separate cysteine substitution to show how the compiler evaluates a contact before and after side-chain projection.

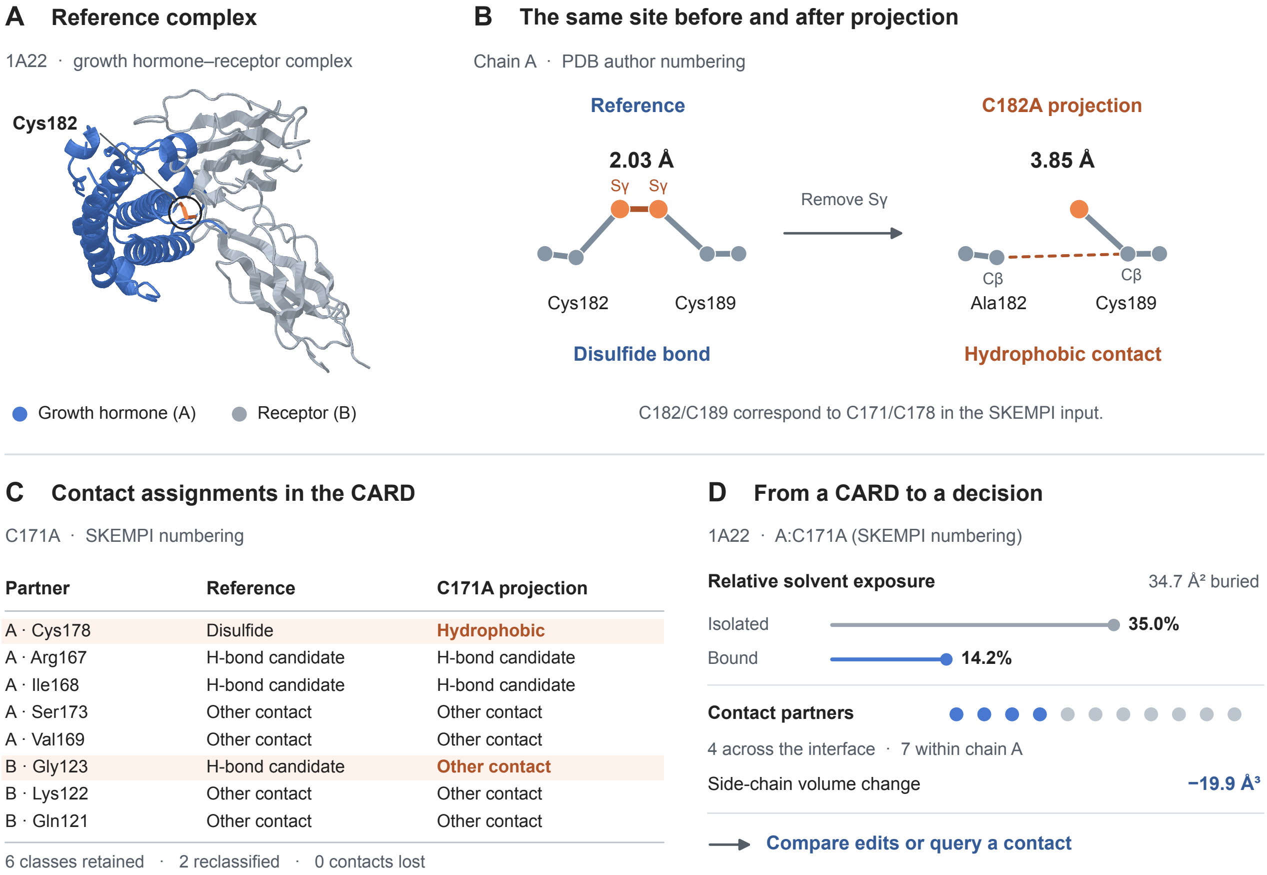



**C Contact assignments in the CARD**

C171A · SKEMPI numbering

| Partner | Reference | C171A projection |
|---|---|---|
| A · Cys178 | Disulfide | **Hydrophobic** |
| A · Arg167 | H-bond candidate | H-bond candidate |
| A · Ile168 | H-bond candidate | H-bond candidate |
| A · Ser173 | Other contact | Other contact |
| A · Val169 | Other contact | Other contact |
| B · Gly123 | H-bond candidate | **Other contact** |
| B · Lys122 | Other contact | Other contact |
| B · Gln121 | Other contact | Other contact |

6 classes retained · 2 reclassified · 0 contacts lost



The reference is the G120R human growth hormone–receptor complex deposited as 1A22 (Clackson et al., 1998). Cys182 packs against the receptor and forms a disulfide within the hormone chain. Its relative exposure falls from 35.0% with the receptor removed to 14.2% in the intact complex, at fixed hormone coordinates.

In the four panels of Supplementary Fig. R1.S1, hormone Cys182 and Cys189 map to A:Cys171 and A:Cys178 in the processed G120R construct. Receptor Gly368 maps to B:Gly123. Projecting A:Cys171 onto alanine removed its disulfide sulfur ($S_\gamma$) and retained its $C_\beta$. The reference $S_\gamma$–$S_\gamma$ distance was 2.030 Å. After projection, the closest pair was $C_\beta$(171)–$S_\gamma$(178) at 3.054 Å. The two $C_\beta$ atoms, 3.851 Å apart, satisfied the 4.5 Å hydrophobic criterion. Across the interface, the reference $S_\gamma$ of A:Cys171 was 3.468 Å from the backbone N of B:Gly123, within the 2.2–3.5 Å candidate hydrogen-bond interval. The projected $C_\beta$–N distance of 4.257 Å gave an untyped close contact. Recompilation reproduced all eight displayed assignments, including both changes of class. The compiler implementation and replay scripts are being organized for public release in version 2 of this preprint.

#### Supplementary Fig. R1.S2. An agent query and examples of atom-level interface evidence

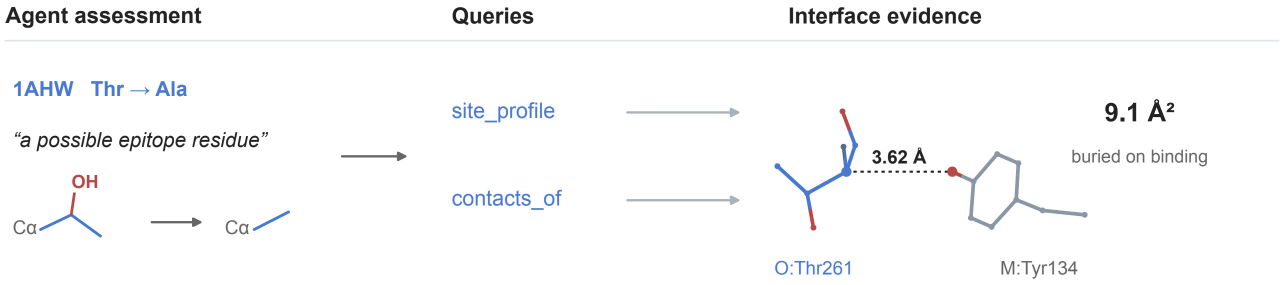


**Separate tool-query example.** The agent assessed a Thr-to-Ala substitution in 1AHW. Burial was 9.1 $Å^2$. The displayed-neighbor query returned Tyr134 at 3.62 Å (masked identifiers). The full site record contains two cross-interface neighbors.

**Examples of atom pairs across four interface types.** The four distances were measured in PyMOL 3.0.3 from deposited heavy-atom coordinates, using the author chain and residue identifiers below.

| PDB | Interface | Atom on macromolecule | Opposing atom | Distance (Å) |
| --- | --- | --- | --- | --- |
| 1A22 | Hormone–receptor | A:Cys182 SG | B:Gly368 N | 3.468 |
| 3B8A | Hexokinase–glucose | X:Asp211 OD1 | X:BGC501 O4 | 2.623 |
| 1DNH | DNA–Hoechst 33258 | B:DT20 O2 | B:HT25 N1 | 2.781 |
| 8D28 | RNA–theophylline | A:C22 N3 | A:TEP101 N7 | 2.854 |

For the DNA and RNA examples, a 4.5 Å heavy-atom cutoff defines the contact neighborhood.

**Surface views and contact assignments.** The two exposure views use one camera and identical 1A22 chain A coordinates. The orange patch marks Cys182. Removing chain B reveals the surface it shields in the complex. PyMOL rendered the molecular surfaces with a 1.4 Å probe. The seven stick models use deposited coordinates from 1A22 and 1BP3.

#### Supplementary Fig. R1.S3. Electrostatic potential along the DNA minor groove

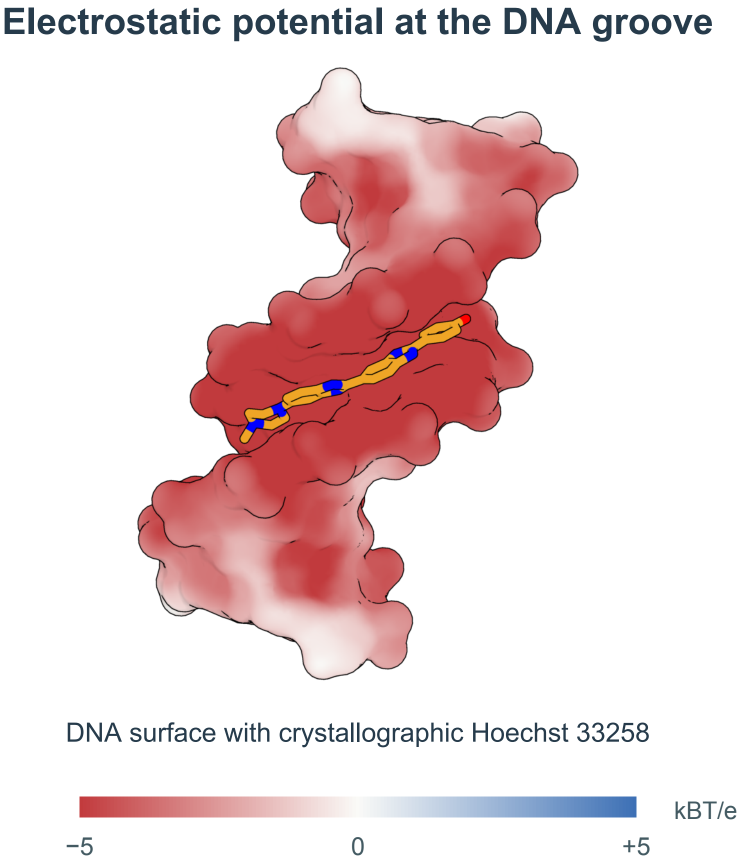


Hoechst 33258 follows a region of negative electrostatic potential along the minor groove of the 1DNH duplex. The ligand is shown in its crystallographic pose. The DNA alone defines the solute charges and dielectric boundary. Red and blue mark negative and positive potential, respectively, on a scale from $-5$ to $+5\ k_\mathrm{B}T/e$.

PDB2PQR 2.1.2 added hydrogens and assigned AMBER charges and radii to DNA chains A and B with the deposited heavy atoms fixed. The duplex has a net charge of $-22e$. APBS 1.5 solved the linearized Poisson–Boltzmann equation at 298.15 K in 0.15 M monovalent electrolyte. The solute and solvent relative permittivities were 2.0 and 78.5, respectively. The fine grid contained $129^3$ points at 0.5 Å spacing. PyMOL sampled the potential one solvent-probe radius (1.4 Å) beyond the molecular surface and mapped it back onto that surface.

#### Supplementary Table R1.1. Input lengths for a matched structural question

We paired the same written question about 1A22 Cys182Ala with each of three inputs. This identified, single-structure replay measures complete prompt length. The Figure 1B inset instead compares mean structural-record lengths over 3,945 variants, using only the interacting chains’ PDB ATOM text as its denominator. Token counts in this table refer to the written input, including evidence delimiters, using `o200k_base` (`tiktoken` 0.14.0).

| Evidence supplied | Evidence alone | Full written input |
| --- | ---: | ---: |
| Deposited PDB file | 129,977 | 130,041 |
| Full processed coordinate file used by SEAMS | 121,086 | 121,150 |
| Site-specific SEAMS record (JSON) | 1,251 | 1,315 |

The deposited and processed files contain the same 3,113 coordinate records (3,044 protein atoms and 69 heteroatom records), with matching atom names, residue identities, chains and positions. The deposited file also contains headers and crystallographic metadata. The two residue-numbering conventions are mapped in Supplementary Fig. R1.S1.

*Common task text.* “Assess the effect of the Cys182Ala substitution in human growth hormone on binding to its receptor in PDB entry 1A22. Cys182 in chain A corresponds to Cys171 in the SKEMPI coordinate file. Identify the structural evidence supporting your assessment.” The evidence was enclosed in <evidence> and </evidence> on separate lines.

#### Supplementary Table R2.1. SEAMS and FoldX rankings of single substitutions

| Cohort | SEAMS L20 $\rho$ ($n$) | FoldX 5.1 $\rho$ ($n$) | Difference |
| --- | ---: | ---: | ---: |
| Full benchmark | 0.535 (3,945) | 0.433 (3,913) | +0.102 |
| Antibody–antigen subset | 0.555 (551) | 0.291 (548) | +0.264 |

Each Spearman correlation uses all variants scored by that method in the indicated cohort. The difference is the SEAMS L20 correlation minus the FoldX 5.1 correlation. The antibody–antigen subset is part of the full benchmark.

*Pooled versus within-complex ranking against eight scalar descriptors.* Across the 3,548 paired substitutions in the 96 complexes with at least ten variants each, pooling all variants gave Spearman $\rho = 0.514$ with eight scalar interface descriptors and 0.531 with SEAMS ($\Delta\rho = +0.016$ from unrounded values). Ranking within each complex and weighting the 96 complexes equally gave mean $\rho = 0.447$ and 0.498, respectively ($\Delta\rho = +0.051$; Fig. 2D).

### Supplementary Fig. R2.S1. A charge reversal at two interfacial ion pairs

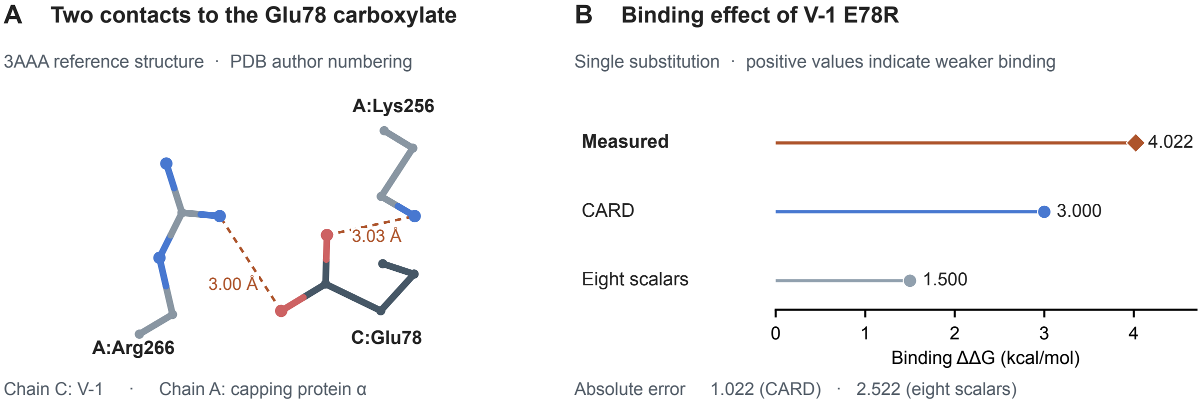


**(A)** In the reference complex (PDB 3AAA), the carboxylate of V-1 Glu78 (chain C) contacts two basic groups on the actin capping protein $\alpha$ subunit (chain A). The Glu78 OE2–Arg266 NH1 distance is 3.00 Å, and the Glu78 OE1–Lys256 NZ distance is 3.03 Å. These residues correspond to C:Glu77, A:Arg258 and A:Lys248 in the processed SKEMPI structure. Replacing glutamate with arginine removes the carboxylate that forms both ion pairs.

**(B)** Surface plasmon resonance at 20 °C and pH 7.0 gave dissociation constants of 0.021 $\mu$M for wild-type V-1 and 21 $\mu$M for Glu78Arg binding to wild-type capping protein. This 1,000-fold increase in $K_{\mathrm{D}}$ corresponds to a binding penalty $RT \ln(K_{\mathrm{D},mut}/K_{\mathrm{D},WT})$ of +4.02 kcal mol$^{-1}$. The predictions were +1.50 kcal mol$^{-1}$ with eight scalars and +3.00 kcal mol$^{-1}$ with SEAMS. Across all 4,191 paired substitutions, Glu78Arg had the largest reduction in absolute error with SEAMS (1.50 kcal mol$^{-1}$).

*Source.* Takeda et al., *PLoS Biology* **8**, e1000416 (2010), Figure 2B and Table S2. The structural distances use deposited atom names and author residue numbers.

#### Additional single-substitution interfaces

Figure 2G and Supplementary Figs. R2.S2–R2.S3 illustrate ten single substitutions chosen after comparison with experiment. We matched one affinity measurement per variant to an interface-core or rim site and required agreement between the two sources of measured binding free energies to within 0.015 $\mathrm{kcal\,mol^{-1}}$. Across 296 eligible substitutions in 22 complexes, Opus with SEAMS had the smaller absolute error for 161 and FoldX for 135. The ten illustrations span ten different complexes and were drawn from the former group. Binding $\Delta\Delta G = RT \ln(K_{D,\mathrm{mut}}/K_{D,\mathrm{ref}})$ is positive for weaker binding.

The case-specific FoldX values come from Deng et al. (ICML 2025, 267, 13129–13151, preprint DOI 10.48550/arXiv.2507.05502). We reversed the signs of both the experimental and predicted columns of their published table to use the convention above. The Opus values are recorded single-turn predictions made with SEAMS. For the three cases in Figure 2G, the primary affinity reports are PMID 12206766 (1N8Z), 28740607 (5XCO), and 9050834 (1IAR). Each supplementary panel gives its PDB accession and primary affinity report.

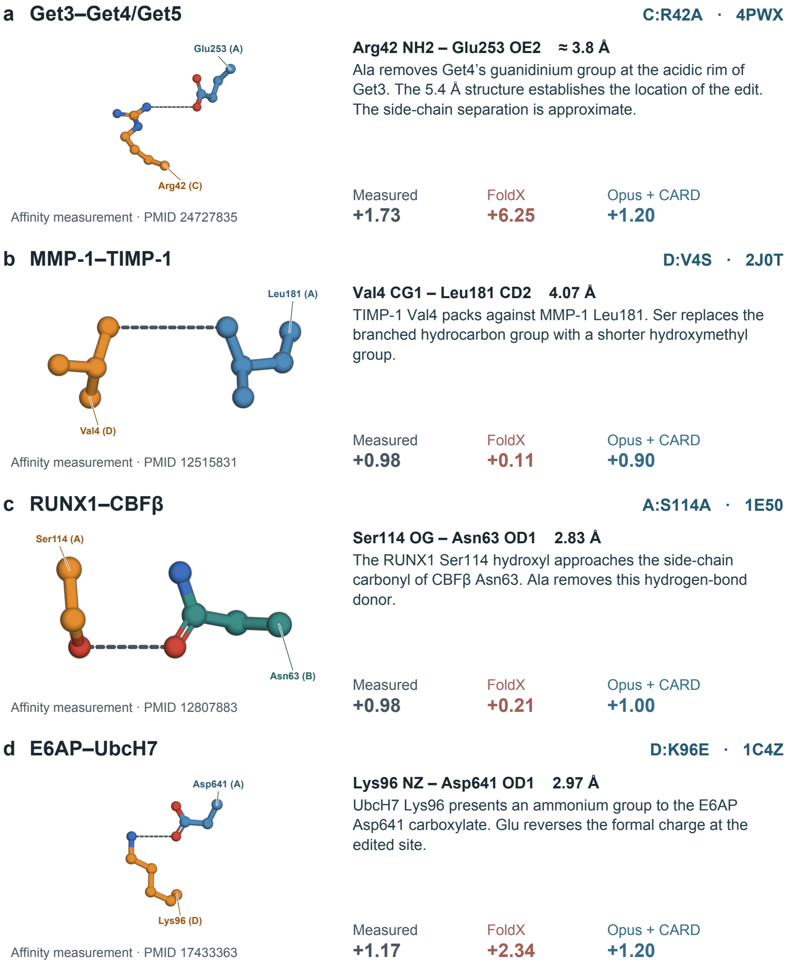


Supplementary Fig. R2.S2: **Removing or replacing groups at four protein interfaces.** Reference structures locate the guanidinium group of Get4 Arg42 (a), the branched side chain of TIMP-1 Val4 (b), the hydroxyl of RUNX1 Ser114 (c), and the ammonium group of UbcH7 Lys96 (d). Values below each description give the measured and predicted binding $\Delta\Delta G$ in $\mathrm{kcal\,mol^{-1}}$. Atom labels follow the deposited coordinates.

#### a Growth hormone–prolactin receptor

**A:E65A · 1BP3**

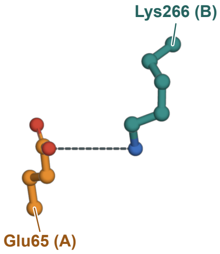


Affinity measurement · PMID 2014261

**Glu65 OE2 – Lys266 NZ 4.00 Å**

The hormone Glu65 carboxylate lies near a receptor lysine at the edge of the interface. The small measured penalty accompanies loss of this solvent-accessible group.

| Measured | FoldX | Opus + CARD |
| --- | --- | --- |
| **+0.55** | **−0.44** | **+0.40** |

#### b Ufd2–Rad23

**A:E49A · 3M62**

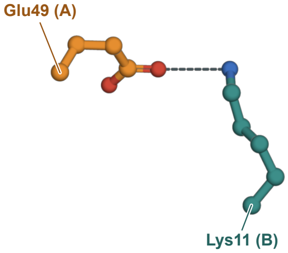


Affinity measurement · PMID 20427284

**Glu49 OE1 – Lys11 NZ 2.93 Å**

Ufd2 Glu49 faces Rad23 Lys11 at the interface rim. Substitution with Ala removes the carboxylate while leaving the peptide backbone intact.

| Measured | FoldX | Opus + CARD |
| --- | --- | --- |
| **+1.05** | **+0.18** | **+0.80** |

#### c IZUMO1–JUNO

**B:E45K · 5F4E**

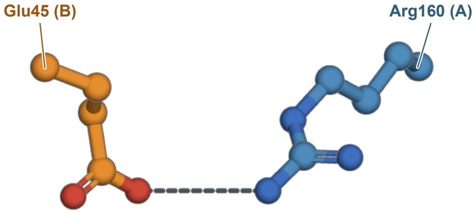


Affinity measurement · PMID 27309818

**Glu45 OE2 – Arg160 NH2 3.36 Å**

JUNO Glu45 faces the IZUMO1 Arg160 guanidinium group. Lys reverses the charge at this position, where the reference interface accommodates a carboxylate.

| Measured | FoldX | Opus + CARD |
| --- | --- | --- |
| **+2.25** | **+1.55** | **+2.40** |

Supplementary Fig. R2.S3: **Removing or reversing a carboxylate at three recognition interfaces.** Growth hormone Glu65 (a) and Ufd2 Glu49 (b) were replaced by Ala. JUNO Glu45 (c) was replaced by Lys. The reference atom pairs locate each carboxylate relative to a basic side chain on its partner. The three values under each example report binding $\Delta\Delta G$ in $\text{kcal mol}^{-1}$. In an independent FoldX calculation on the same measurements (Barnes et al., DOI 10.1021/acsomega.6c01409), the 4PWX R42A prediction was +1.66 $\text{kcal mol}^{-1}$ (measured +1.73). For the other nine single substitutions, Opus with SEAMS gave the smaller absolute error under both FoldX protocols.

#### Validation of the double-mutant comparisons in Figure 3

**Inputs and receipts.** The retrospective queue comprised 34 double substitutions and 45 distinct single substitutions for total binding $\Delta\Delta G$, and 34 separate direct coupling questions. Every input was submitted three times in each arm, yielding 474 total-penalty and 204 direct-coupling calls. The 34 double-mutant estimates alone account for 204 of the 474 total-penalty calls. Every planned job had a distinct recorded request identifier, a response identifier, a normal completion and one finite numeric answer on its first attempt. The figure uses the mean of the three returned values per arm and target.

We checked each request against its prespecified input and verified the request hash. Each SEAMS prompt began with the same masked complex and chain identifiers, sequences, substitutions and assay fields as its control counterpart. The appended fields described structure and changes projected under the substitution model. The two arms used the recorded model `claude-opus-5-5`, the same task-specific system prompt, medium effort, a 2,048-token output limit and no tools. Requests contained neither measured affinities nor binding-change labels. Full sequences were present, so this check does not rule out recognition of a previously published complex or exposure during model training. The unit of comparison is a double-mutant cycle; repeated calls and shared single mutants do not add independent complexes.

**Experimental endpoints and limits.** All 79 distinct affinity labels were checked against their original SKEMPI 2.0 row as $RT \ln(K_{D,\mathrm{mut}}/K_{D,\mathrm{wt}})$, using the reported assay temperature. For each measured cycle, $\varepsilon = \Delta\Delta G_{12} - \Delta\Delta G_1 - \Delta\Delta G_2$. The derived prediction applies the same subtraction to the three predicted values. The direct prediction uses a separate query. The nine nominal sequence clusters include two related Ras clusters. Assay pH was available for six of the 34 cycles; complete agreement of constructs and buffers across individual measurements has not been independently established.

**Supplementary Table R3.2. Mean absolute error in 34 measured double-mutant cycles.** All entries are in kcal $mol^{-1}$. The zero-coupling baseline assigns the double mutant the sum of the two single-mutant penalties.

| Target | Without SEAMS | With SEAMS | Zero coupling |
| --- | ---: | ---: | ---: |
| Total binding penalty | 1.331 | 1.147 | — |
| Coupling from double and singles | 0.725 | 0.761 | 0.579 |
| Coupling predicted directly | 0.670 | 0.694 | 0.579 |

**Structural examples and source files.** The three structures in Figure 3G–I were originally selected to illustrate chemistry among cases in which a SEAMS-assisted estimate was closer to experiment than the corresponding FoldX estimate. Figure 3 uses the matched sequence/SEAMS model calls for these three examples and reports all 34 doubles in panels B–E. Panel F compares 77 pairs from 29 mutants in six assay groups across five complexes. All measured pairs differed. Predicted ties (four without and three with SEAMS) received no credit. Outside the 298 K Ras–RalGDS series, the scores were 25/41 and 24/41, respectively. The SKEMPI primary references are PMID 28389644 (5M2O), 11148036 (2PCC), and 15236966 (4G0N). We verified all six distances against the coordinates used for rendering. The R3 source table links each cycle to three SKEMPI rows and four model tasks. The `direct_contact_in_prompt` field is listed when at least one of the two site records names the other site among its reported contact partners. Absence from these lists does not establish absence of physical contact. The R3 manifest lists request and receipt hashes and all 678 returned values. The 226 distinct requests are named by SHA-256 hash.

### Additional double-substitution interfaces

Of the 34 double substitutions tested with Opus, 31 had matched two-chain FoldX values spanning seven complexes. Opus with SEAMS had the smaller absolute error on the measured total binding $\Delta\Delta G$ in 16 cases and FoldX in 15. The three examples in Figure 3G–I and the seven in Supplementary Figs. R3.S1–R3.S2 were selected from those 16 cases and cover four complexes. The main figure compares the two matched Opus inputs. The supplementary panels compare SEAMS with FoldX. Each Opus value is the mean of three direct predictions. The three main-figure affinity reports are PMID 28389644 (5M2O), 11148036 (2PCC), and 15236966 (4G0N). Distances were measured in the deposited reference structures. In 1LFD the Ras chain B labels follow sequence numbering, 200 below the deposited numbers. Thus Tyr40 in the figure is Tyr240 in the coordinate file.

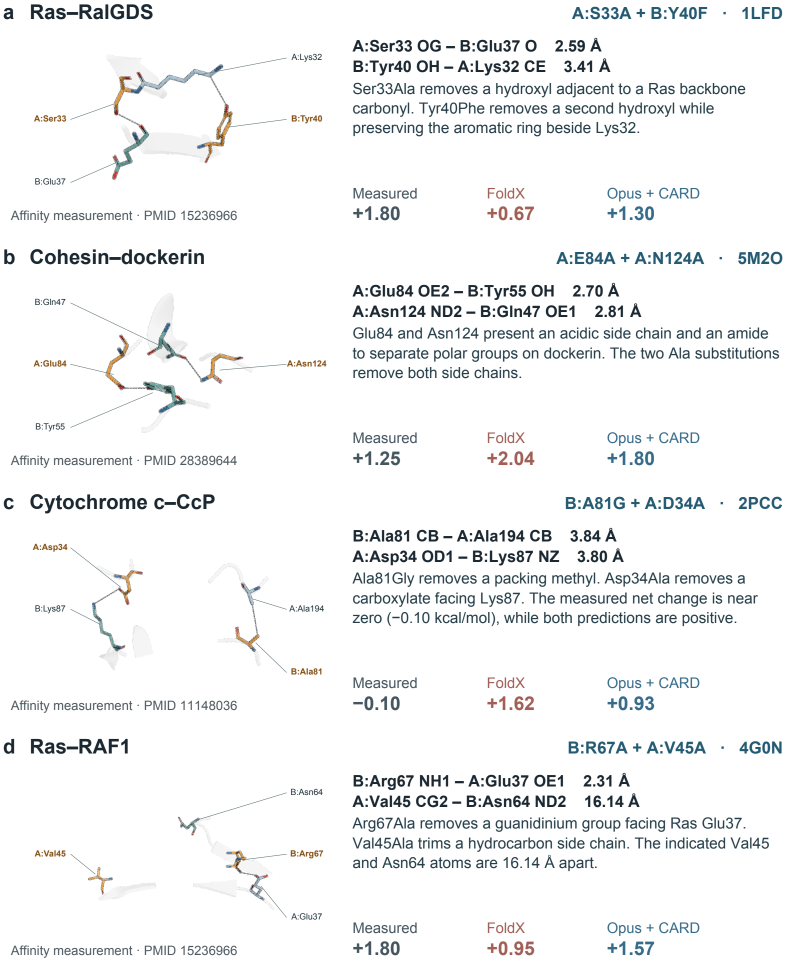



Supplementary Fig. R3.S1: **Paired changes in polarity and packing.** The panels locate S33A/Y40F at the Ras–RalGDS interface (a), E84A/N124A in cohesin (b), A81G/D34A across the cytochrome *c*–cytochrome *c* peroxidase interface (c), and R67A/V45A across the Ras–RAF1 interface (d). Holding cytochrome *c* A81G fixed connects panel c to the Ala81Gly/Val197Ala pair in Figure 3H. Replacing the accompanying D34A edit with V197A raises the measured binding penalty by 2.20 $\mathrm{kcal\,mol^{-1}}$. Opus with SEAMS gives a change of +0.57 and FoldX gives −0.43 $\mathrm{kcal\,mol^{-1}}$. The energetic comparison uses the measured total $\Delta\Delta G$ of the double mutant and both predictions, in $\mathrm{kcal\,mol^{-1}}$.

#### **a** Ras–RalGDS

**A:H53A + B:V29A · 1LFD**

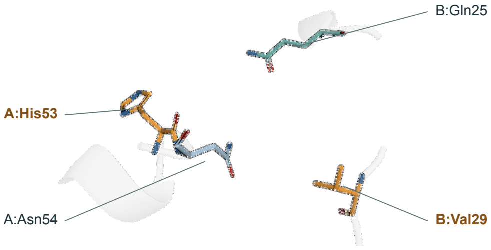


Affinity measurement · PMID 15236966

**A:His53 CD2 – B:Gln25 NE2 7.12 Å**
**B:Val29 CG2 – A:Asn54 OD1 5.08 Å**

The indicated cross-chain atom pairs are 7.12 and 5.08 Å apart. The measured loss of affinity therefore calls for an explanation beyond these two atom pairs.

| Measured | FoldX | Opus + CARD |
| --- | --- | --- |
| **+2.00** | **−0.66** | **+0.50** |

#### **b** Ras–RalGDS

**A:Y31F + B:Y40F · 1LFD**

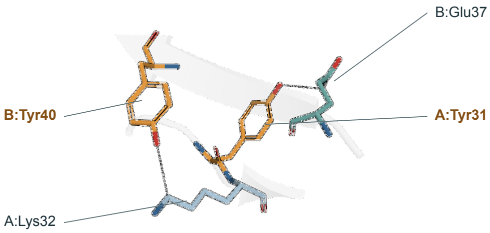


Affinity measurement · PMID 15236966

**A:Tyr31 OH – B:Glu37 OE1 2.96 Å**
**B:Tyr40 OH – A:Lys32 CE 3.41 Å**

Both Tyr-to-Phe substitutions preserve an aromatic ring. Tyr31’s hydroxyl faces a carboxylate oxygen, whereas Tyr40’s hydroxyl lies beside the aliphatic part of Lys32.

| Measured | FoldX | Opus + CARD |
| --- | --- | --- |
| **+2.60** | **+0.54** | **+1.13** |

#### **c** Ras–RAF1

**B:Q66A + A:R41A · 4G0N**

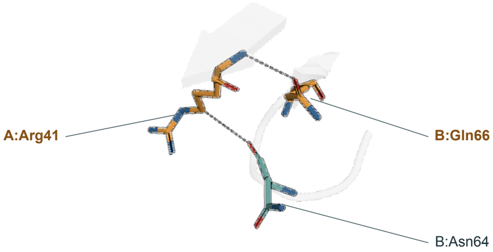


Affinity measurement · PMID 15236966

**B:Gln66 OE1 – A:Arg41 N 2.80 Å**
**A:Arg41 CD – B:Asn64 O 3.06 Å**

Gln66 approaches the Arg41 backbone amide, which remains in Ala. Substitution at Gln66 removes the side-chain amide. Arg41Ala also removes its guanidinium group.

| Measured | FoldX | Opus + CARD |
| --- | --- | --- |
| **+1.30** | **+1.97** | **+1.60** |

Supplementary Fig. R3.S2: **Three double substitutions at Ras effector interfaces.** In Ras–RalGDS, H53A/V29A samples two positions whose indicated cross-chain atom pairs are separated by more than 5 Å (a). Both Y31F/Y40F edits retain the aromatic ring (b). In Ras–RAF1, Q66A/R41A removes two side-chain functional groups while preserving the Arg41 backbone amide (c). Binding $\Delta\Delta G$ values are in $\text{kcal mol}^{-1}$.

#### Supplementary Table R3.1. The binding cost of a Ras substitution depends on its RalGDS partner

Isothermal titration calorimetry at 298 K measured both single substitutions and their combination against the same reference. The two side chains approach within 4.14 Å in the reference complex (PDB 1LFD). Ras Gln25 corresponds to B:Gln225 in the deposited coordinates. RalGDS Asn29 is A:Asn29 in the deposited structure and Asn16 in the processed SKEMPI structure.

| Variant or comparison | Binding free energy change (kcal $mol^{-1}$) |
| --- | ---: |
| RalGDS Asn29Ala | +0.302 |
| Ras Gln25Ala | +0.900 |
| Sum of the single-mutant penalties | +1.202 |
| Measured double-mutant penalty | +0.302 |
| Measured departure from additivity, $\varepsilon$ | −0.900 |
| Cycle-derived $\varepsilon$, Opus with SEAMS | −0.467 |
| Cycle-derived $\varepsilon$, Opus without SEAMS | −0.133 |

We calculated $\varepsilon = \Delta\Delta G_{AB} - \Delta\Delta G_A - \Delta\Delta G_B$ for experiment and for the corresponding predictions. Ras Gln25Ala weakened binding to reference RalGDS. It added no measurable penalty at the reported precision once Asn29 had been replaced. With SEAMS, the cycle-derived estimate reproduced about 52% of the measured magnitude. When asked for $\varepsilon$ directly, Opus returned means of −0.300 with SEAMS and +0.133 without SEAMS (kcal $mol^{-1}$).

*Sources.* Reference structure 1LFD and Kiel et al., *Journal of Molecular Biology* (2004).

#### Supplementary Table R4.1. Recall of increases and decreases in enzyme turnover

Both arms predicted the same 2,150 enzyme–substrate records. For each record, the reference turnover ratio is $q = k_{\mathrm{cat,mut}}/k_{\mathrm{cat,WT}}$. A hit requires the measured ratio and the predicted ratio to satisfy the same threshold.

| | | Control | | SEAMS | | |
|---|---:|---:|---:|---:|---:|---:|
| Measured change | Records | Hits | Recall (%) | Hits | Recall (%) | $\Delta$ (pp) |
| Increase ($q > 1$) | 476 | 8 | 1.68 | 13 | 2.73 | +1.05 |
| Decrease ($q < 1$) | 1,656 | 1,649 | 99.58 | 1,646 | 99.40 | −0.18 |
| Increase ($q > 2$) | 217 | 2 | 0.92 | 2 | 0.92 | +0.00 |
| Decrease ($q < 0.5$) | 1,267 | 1,170 | 92.34 | 959 | 75.69 | −16.65 |

$\Delta$ gives SEAMS recall minus control recall in percentage points (pp). Recall is the fraction of records meeting the measured threshold that also meet the predicted threshold. The first two rows describe direction. Eighteen records had measured turnover equal to wild type and fall outside both rows. The two stricter thresholds describe subsets of the corresponding directional groups. Counts were computed on the $\log_{10} q$ scale using strict inequalities at 0, $\log_{10} 2$ and $-\log_{10} 2$.

#### Supplementary Table R4.2. Predicting turnover from enzyme and substrate context.

| Input or paired comparison | Record-weighted MAE ($\log_{10}$ units) | Enzyme-weighted MAE ($\log_{10}$ units) |
|---|---:|---:|
| Minimal input (includes substrate name) | 0.853 | 0.830 |
| Enzyme context | 0.831 | 0.779 |
| Full SEAMS | 0.792 | 0.723 |
| Full SEAMS minus enzyme context | −0.039 | −0.056 |

All three inputs were scored on the same 2,144 records from 391 enzymes using the pooled wild-type turnover for each enzyme–substrate pair. The final row isolates the error reduction from adding substrate chemistry and pose-derived geometry while retaining the enzyme context and substrate name.

#### Supplementary Table R4.3. Ordering the effects of a substitution on two substrates

Figure 4E compares pairs of distinct substrates for the same enzyme carrying the same substitution or set of substitutions. Within the 2,144 records with all three predictions, 442 enzyme–substitution groups from 143 enzymes yielded 878 eligible pairs. The measured mutant-to-wild-type turnover ratios were equal in 24 pairs. The remaining 854 pairs from 136 enzymes had an experimental order against which each prediction could be scored.

| Input | Correct order | Predicted tie | Reversed order |
| --- | --- | --- | --- |
| Minimal input | 311 (36.4%) | 264 (30.9%) | 279 (32.7%) |
| Enzyme context | 325 (38.1%) | 254 (29.7%) | 275 (32.2%) |
| Full SEAMS | 350 (41.0%) | 228 (26.7%) | 276 (32.3%) |

Each percentage uses all 854 pairs. For each substrate, the turnover ratio uses its own benchmark wild-type reference. Equal predicted ratios count as a predicted tie. Each evaluable pair contributes once, so groups assayed on several substrates can contribute multiple pairs. The two substrate records in a pair can differ in assay conditions.

#### Screening 80 variants per PDZ–peptide interface

Five PDZ–peptide interactions contributed 80 variants each. The structures were the AlphaFold3 models reported by Martí-Aranda and Lehner (DOI 10.1038/s41467-026-71005-x). The reference binding $\Delta\Delta G$ values came from the authors’ MoCHI fits to AbundancePCA and BindingPCA measurements. After excluding all 100 variants in the earlier pilot, an identity hash determined pool membership. The five pools span three domains in the PDZ family.

Each pool was submitted to the same model (`claude-opus-5-5`) in three fresh sessions per arm. Both arms saw the same candidates in the same order and had the same access to site and substitution queries. One arm received the compiled SEAMS records at the outset. Both used medium effort, with a maximum of 160 tool calls and four model responses of up to 8,192 output tokens each. Reference outcomes were withheld until scoring.

**Supplementary Table R5.1. First choice and ranking of all submitted lists.**

| Interaction | Gap (kcal $mol^{-1}$) | $\rho$, list | $\rho$, scores | Strictly valid |
| --- | --- | --- | --- | --- |
| ERBIN PDZ1–CRIPT | 1.276 / 1.311 | 0.398 / 0.399 | 0.396 / 0.396 | 3/3 / 3/3 |
| NHERF3 PDZ1–DAP-1 | 0.673 / 0.711 | 0.235 / 0.112 | 0.236 / 0.115 | 3/3 / 2/3 |
| NHERF3 PDZ1–UHMK1 | 0.526 / 0.293 | 0.479 / 0.417 | 0.491 / 0.426 | 3/3 / 3/3 |
| PSD95 PDZ2–CRIPT | 0.578 / 0.516 | 0.286 / 0.265 | 0.281 / 0.277 | 3/3 / 2/3 |
| PSD95 PDZ2–GluN2A (NMDAR2A) | 0.241 / 1.300 | 0.369 / 0.143 | 0.373 / 0.155 | 2/3 / 3/3 |
| Five interactions | 0.659 / 0.826 | 0.354 / 0.267 | 0.355 / 0.274 | 14/15 / 13/15 |

Paired entries throughout give SEAMS first and the control second. The gap is the reference $\Delta\Delta G$ of the first choice minus the pool minimum. List $\rho$ uses the submitted order of the 80 candidates. Score $\rho$ uses the 80 numerical predictions with average ranks for ties. Each interaction mean uses three lists per arm. Overall means weight interactions equally. All 30 sessions returned a complete list and 80 finite scores.

**Supplementary Table R5.2. Effect of applying the strict output criteria to both arms.**

| Rule | Interfaces | Pairs | Gap | $\rho$, list | $\rho$, scores | MAE |
| --- | --- | --- | --- | --- | --- | --- |
| All three pairs valid | 2 | 6 | 0.901 / 0.802 | 0.439 / 0.408 | 0.444 / 0.411 | 0.587 / 0.560 |
| Any valid pair | 5 | 12 | 0.646 / 0.865 | 0.355 / 0.275 | 0.358 / 0.280 | 0.621 / 0.638 |

ERBIN–CRIPT and NHERF3–UHMK1 passed all strict checks in all three pairs. Using every pair that passes in both arms gives 12 pairs across all five interactions. Gap and MAE are in kcal $mol^{-1}$. Three individual outputs failed a strict requirement. In the control arm, DAP-1 run 3 contained an invalid evidence reference and PSD95–CRIPT run 2 failed the evidence and order checks. In the SEAMS arm, the GluN2A run 3 list differed from the numerical order at one adjacent pair. Supplementary Table R5.1 retains each list as submitted. Across the other four interactions after omitting GluN2A, the first-choice gaps were 0.763 / 0.708 kcal $mol^{-1}$ and list correlations were 0.350 / 0.298.

#### Resource use and delivery of complete rankings

**Supplementary Table R5.3. Resources consumed by all 80-candidate sessions (sum of three sessions per interaction).**

| Interaction | Total tokens | Total seconds | Queries | Est. USD |
| --- | ---: | ---: | ---: | ---: |
| ERBIN PDZ1–CRIPT | 335,066 / 67,722 | 139.0 / 138.4 | 0 / 18 | 1.596 / 0.507 |
| NHERF3 PDZ1–DAP-1 | 337,118 / 33,960 | 131.1 / 121.5 | 0 / 0 | 1.582 / 0.349 |
| NHERF3 PDZ1–UHMK1 | 337,661 / 64,056 | 118.9 / 145.3 | 0 / 14 | 1.563 / 0.509 |
| PSD95 PDZ2–CRIPT | 341,754 / 33,528 | 132.3 / 115.5 | 0 / 0 | 1.610 / 0.342 |
| PSD95 PDZ2–GluN2A | 344,460 / 32,936 | 140.2 / 109.7 | 0 / 0 | 1.620 / 0.330 |
| All sessions | 1,696,059 / 232,202 | 661.5 / 630.5 | 0 / 32 | 7.971 / 2.037 |

Each interaction row sums three sessions per arm, including outputs that failed the strict checks. Time is the sum of observed session durations, measured from the start of a session to receipt and processing of the final answer. Offline compilation and preflight token counting are excluded. The token total combines uncached input, cache creation, cache reads and output. The 32 queries came from two control sessions. Neither arm queried a tool in the GluN2A example.

**Supplementary Table R5.4. Resources per strictly valid 80-candidate list.**

| Interaction | Tokens / list | Seconds / list | Est. USD / list |
| --- | ---: | ---: | ---: |
| ERBIN PDZ1–CRIPT | 111,689 / 22,574 | 46.3 / 46.1 | 0.532 / 0.169 |
| NHERF3 PDZ1–DAP-1 | 112,373 / 16,980 | 43.7 / 60.8 | 0.527 / 0.175 |
| NHERF3 PDZ1–UHMK1 | 112,554 / 21,352 | 39.6 / 48.4 | 0.521 / 0.170 |
| PSD95 PDZ2–CRIPT | 113,918 / 16,764 | 44.1 / 57.8 | 0.537 / 0.171 |
| PSD95 PDZ2–GluN2A | 172,230 / 10,979 | 70.1 / 36.6 | 0.810 / 0.110 |
| All sessions | 121,147 / 17,862 | 47.3 / 48.5 | 0.569 / 0.157 |

Each cell divides the resources spent on all attempts by the number of strictly valid lists in the same interaction and arm (Supplementary Table R5.1). The pooled denominator is 14 valid SEAMS lists or 13 valid control lists. Dollar amounts use the study rates of $4.00 for uncached input, $5.00 for cache creation, $0.20 for cache reads and $20.00 for output per million tokens in each category. The combined estimate for both arms is $10.01. These estimates describe model usage and exclude offline processing, infrastructure charges and billing adjustments.

**Supplementary Table R5.5. Independent sessions on PSD95 PDZ2–GluN2A.**

| Session | Rank of first choice | Gap (kcal $mol^{-1}$) | $\rho$, list |
| --- | ---: | ---: | ---: |
| 1 | 6 / 46 | 0.160 / 1.234 | 0.428 / 0.195 |
| 2 | 6 / 54 | 0.160 / 1.377 | 0.353 / 0.125 |
| 3 | 16 / 53 | 0.404 / 1.290 | 0.326 / 0.108 |

All six lists contained 80 distinct candidates. The first two SEAMS sessions chose the same variant. The top choice in the third SEAMS session was unchanged by the inconsistency at a lower rank. Each comparison uses the experimental-model reference for the same fixed candidate pool.

#### How candidate-pool size changes the comparison

The smaller-pool experiments used SKEMPI-derived tasks that varied candidate-pool size across eligible complexes with three paired sessions per arm and pool. The 80-candidate PDZ study used separate interactions, candidate records, and model-output limits.

**Supplementary Table R5.6. Nested candidate pools with three sessions per arm and pool.**

| Pool size | Systems | Pairs valid | Gap (kcal $mol^{-1}$) | $\rho$, scores | Est. USD / list |
| ---: | ---: | ---: | ---: | ---: | ---: |
| 5 | 6 | 17/18 | 0.853 / 1.043 | 0.144 / 0.206 | 0.042 / 0.056 |
| 10 | 4 | 10/12 | 0.607 / 0.698 | 0.414 / 0.404 | 0.076 / 0.101 |
| 20 | 1 | 3/3 | 0.192 / 0.360 | 0.454 / 0.455 | 0.139 / 0.166 |
| 40 | 1 | 1/3 | 0.074 / 0.651 | 0.385 / 0.320 | 0.854 / 0.366 |

The study scheduled 72 sessions (36 pairs). Sixty-six passed all checks, four failed a format or order check, and two ended with truncated output. SEAMS passed in 34/36 sessions and control in 32/36. Quality estimates average eligible paired repeats within a complex and then weight complexes equally at each size. Costs include all attempts and use the number of strictly valid lists in each arm as the denominator. Only one of three planned pairs passed both arms’ checks at $N = 40$.

##### What information did the agent request?

Figure 5A evaluates 117 paired single variants. With identical numerical facts supplied in both arms, adding SEAMS annotations reduced external queries from 1.513 to 0.766 per variant (paired difference −0.746, −49.3%). Repeats were averaged within variant before weighting variants equally. Seven of the 15 omitted fields could be derived from the retained values. Across the three scheduled repeats in the numerical-facts arm, 483 of 534 calls (90.4%) requested site annotations. After querying, MAE was 0.840 kcal $mol^{-1}$ with numerical facts and 0.838 kcal $mol^{-1}$ with SEAMS (a separate mutation-and-sequence control also gave MAE 0.840 kcal $mol^{-1}$).

#### Supplementary Table R5.7. Coverage of the 2SNI contact-distance grid at matched simulation budgets

Two paired starting poses, one selected with SEAMS and one without, were each propagated under two protocols. Continuous dynamics advanced from the previous segment endpoint. The adaptive runs started afresh from the corresponding validated equilibration restart, using fresh thermostat seeds matched between the two adaptive arms. After each of the first three 5 ns rounds, the controller chose among the five saved 1 ns endpoints in that round. It restarted from the endpoint whose distance bin had received the fewest visits accumulated in that arm, resolving ties in favor of the earliest endpoint. An internal restart preserved its coordinates, velocities, box and solvent. Thus the abscissa in Figure 5F counts all integration time spent, including time accumulated on different branches.

| | Adaptive restarts | | Continuous dynamics | |
|---:|---:|---:|---:|---:|
| Sampling (ns) | Control start | SEAMS start | Control start | SEAMS start |
| 5 | 14 | 13 | 15 | 13 |
| 10 | 14 | 17 | 17 | 15 |
| 15 | 14 | 18 | 18 | 16 |
| 20 | 17 | 18 | 18 | 16 |

For each saved frame, $d_1$ is the distance from CI2 Met59 O to subtilisin Asn155 ND2 and $d_2$ is its distance to Ser221 N. With both distances in angstroms, the bin is $(\lfloor d_1/0.25 \rfloor, \lfloor d_2/0.25 \rfloor)$. Each entry counts distinct bins visited by the indicated run up to that budget, using one frame every 10 ps and a fixed origin of zero on both axes. Each run contributed 2,000 frames over 20 ns. Different trajectories can reach the same count while sampling different bins. The four trajectories represent one run per protocol and starting pose.

#### Supplementary Fig. R5.S1. Contact-distance coverage from the two paired starting poses

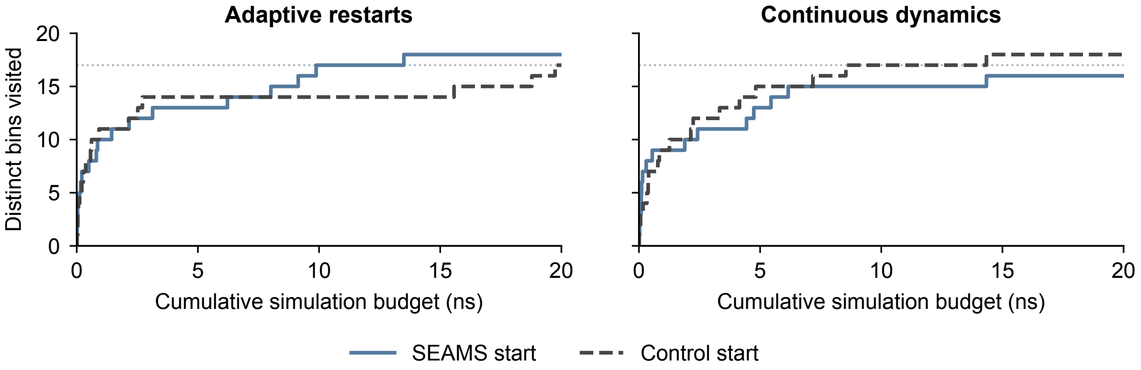



The curves show cumulative coverage over all 2,000 saved frames of each trajectory in this single-pair proof-of-concept demonstration. The dotted horizontal line marks the 17-bin coverage reference shown in Figure 5F. In the adaptive runs it was first reached at 9.88 ns from the SEAMS-selected pose and 19.74 ns from the control pose. Under continuous dynamics the control crossed at 8.54 ns and the SEAMS-selected pose visited 16 bins by 20 ns. This comparison illustrates operational compatibility of SEAMS-exported atom pairs with contact-guided restarts rather than a multi-replicate sampling benchmark.

#### Reference coordinates, exposure and burial

For a substitution $m = (c, i, w, b)$, the input comprises the chain $c$, residue identifier $i$, reference and replacement residues $w, b$, and the chain groups $G_1, G_2$ in reference structure $X$. Each group can contain several chains. The protein parser takes standard amino-acid heavy atoms from PDB ATOM records, retains the residue number with any insertion code, and accepts blank, A or 1 alternate-location identifiers. For duplicate atom names it uses the first accepted entry. Water and ligand atoms are excluded from the protein surface calculation. Recognized metal ions in HETATM records supply coordination evidence. The SEAMS enzyme record handles substrate and cofactor context separately.

The record $z = \mathcal{C}_\kappa(X, m) = (o, u_i, \delta_m, E_i, \pi)$ contains an interface overview $o$, a site description $u_i$, the substitution's property changes $\delta_m$, local contacts $E_i$ and provenance $\pi$. Atom identifiers and all geometric fields refer to the given construct and numbering system. The compiler uses coordinates, residue identities and fixed tables.

##### Accessible area at fixed coordinates

For atom $a$, let $R_a = r_a + 1.4\,\text{Å}$, where $r_a$ is its van der Waals radius (C 1.70, N 1.55, O 1.52, S 1.80, Se 1.90 and P 1.80 Å, with a 1.80 Å fallback). The implementation uses $P = 100$ golden-spiral unit directions $\mathbf{u}_k$ per atom in the Shrake–Rupley surface construction. For atom set $\Omega$ and residue $i$ with heavy atoms $\mathcal{A}_i$,

$$A_i^{\Omega} = \sum_{a \in \mathcal{A}_i} \frac{4\pi R_a^2}{P} \sum_{k=1}^{P} \mathbf{1}[\|\mathbf{x}_a + R_a \mathbf{u}_k - \mathbf{x}_d\| \geq R_d \ \forall d \in \Omega \setminus \{a\}].$$

Compute $A_i^{\text{iso}}$ after removing the opposite partner and $A_i^{\text{cx}}$ in the intact complex, keeping identical coordinates. Define $u = A_i^{\text{iso}}/A_{\max}(w)$, $v = A_i^{\text{cx}}/A_{\max}(w)$, $\Delta A_i = A_i^{\text{iso}} - A_i^{\text{cx}}$ and percent burial $100(u - v)/\max(u, 10^{-9})$. Relative areas retain their computed values, including values above one. The five region assignments use the Levy exposure threshold of 0.25.

| Area change | Relative area | Region |
| --- | --- | --- |
| $u - v \leq 0$ | $u < 0.25$ / $u \geq 0.25$ | interior / surface |
| $u - v > 0$ | $u < 0.25$ | support |
| $u - v > 0$ | $u \geq 0.25$, $v < 0.25$ / $v \geq 0.25$ | core / rim |

Both sides contribute residues with $\Delta A_i > 1.0\ \text{Å}^2$ to $\mathcal{I}$. The interface area is $A_{\text{int}} = \frac{1}{2} \sum_{i \in \mathcal{I}} \Delta A_i$, and the percentage contribution of a site is $100\Delta A_i/\max(2A_{\text{int}}, 10^{-9})$. Areas below 500, from 500 through 1,500, or above 1,500 $\text{Å}^2$ define small, medium, or large interfaces. Of the residues in $\mathcal{I}$, a hydrophobic fraction $\geq 0.60$ gives a predominantly hydrophobic label and $\leq 0.35$ gives a predominantly polar label. Intermediate values give a mixed label. An empty set is reported separately.

#### Contact records and atom assignments

The neighbor distance is $d_{ij} = \min_{a \in \mathcal{A}_i, b \in \mathcal{A}_j} \|\mathbf{x}_a - \mathbf{x}_b\|$. The search covers $d_{ij} \leq 12$ Å, excluding the queried residue and its preceding and following residues in the parsed chain sequence. Neighbors are sorted by distance, then chain and residue number. The first eight pass to the display filter, which removes unassigned pairs. Total and cross-partner counts include all assigned pairs in the search radius. A pair crosses the interface if its residues belong to different partner groups. Its displayed distance is $d_{ij}$, and its atom-pair count uses the strict cutoff $< 5.0$ Å.

##### Assignment priority

Each residue pair receives the first applicable assignment below. The specialized distance for a class can differ from $d_{ij}$.

| | | |
|---|---|---|
| 1 | Disulfide | An explicit SSBOND entry, or two Cys SG atoms within 2.5 Å. |
| 2 | Shared metal | An eligible atom on each residue lies within 2.8 Å of the same ion. |
| 3 | Salt-bridge candidate | The closest atom pair from opposite charge-group lists is within 4.0 Å. |
| 4 | Aromatic | Ring centers are within 5.5 Å and the acute angle between plane normals is $\leq 30^\circ$ or $\geq 60^\circ$. |
| 5 | Hydrogen-bond candidate | The minimum distance between listed polar atoms is 2.2–3.5 Å, inclusive. The rule uses heavy-atom geometry alone. |
| 6 | Hydrophobic | Both residues belong to A,V,L,I,M,F,W,P,C,Y and their closest C–C pair is within 4.5 Å. |
| 7 | Other contact | $d_{ij} \leq 5.0$ Å. Remaining pairs are unassigned. |

Anionic atoms are OD1/OD2 of Asp and OE1/OE2 of Glu. The cationic list comprises Arg NE/NH1/NH2, Lys NZ and His ND1/NE2. His has a charge code of zero. Its protonation state remains open when the classifier assigns a salt-bridge candidate. Ring atom sets comprise CG, CD1, CD2, CE1, CE2 and CZ for Phe/Tyr, CD2, CE2, CE3, CZ2, CZ3 and CH2 for Trp, and CG, ND1, CD2, CE1 and NE2 for His. Each ring plane is fitted to the listed atoms present (at least three).

Hydrogen-bond candidate names are N, O, OXT, OD1, OD2, OE1, OE2, OG, OG1, OG2, OH, ND1, ND2, NE, NE1, NE2, NH1, NH2, NZ, SD and SG. The metal-donor list is OD1, OD2, OE1, OE2, OG, OG1, OH, ND1, NE2, NZ, NE, NH1, NH2, SG, SD, O and N. Recognized ion names are ZN, MG, CA, MN, FE, CU, NI, CO, CD, NA, K, FE2, CU1 and HG. Metal ions contribute no surface occlusion and occupy no residue-neighbor slots.

Local packing is the number of distinct heavy atoms of other residues within 5 Å of any query side-chain atom divided by the number of observed query side-chain atoms. Densities $\leq 5$, between 5 and 12, and $\geq 12$ are labeled loose, moderate and tight, respectively. An absent side chain receives its own label.

#### Substitution projection and residue properties

For reference type $w$ and replacement $b$, retain the observed backbone atoms (N, CA, C, O and OXT) and observed atoms whose names occur in the standard side-chain list of $b$. Assign the replacement type, preserve the coordinates of all retained atoms and reclassify the original residue pairs. Exposure, burial and the surrounding residues refer to the reference geometry. A removed contact is labeled `lost`, an unchanged class `kept`, and a retained contact with a different class `weakened`. This last field encodes reclassification. The three counts sum to the number of detailed contacts. Multi-site records combine site descriptions. Their constituent records carry no fitted coupling term.

The compiler passes source SSBOND records to the projected classifier. On files containing these records the bond declaration takes precedence even if a Cys is replaced. The cleaned SKEMPI protein files lacked explicit SSBOND records, so these pairs were classified by SG–SG geometry. In 1A22 the input Cys171 corresponds to hormone Cys182 in author numbering. Six of its eight contacts retained their class after the C171A projection. The Cys171 SG–chain B Gly123 N distance of 3.468 Å became 4.257 Å for the closest retained pair (CB–N). For Cys178 the shortest projected distance was 3.054 Å (CB171–SG178). Recompilation scripts for Supplementary Fig. R1.S1 are being organized for public release in version 2 of this preprint.

Table C1 gives the lookup values for the differences $\delta_m = (q_b - q_w, V_b - V_w, h_b - h_w)$ and the atom-name masks for the projected contacts. $q$ is the fixed charge code, $V$ the implementation's volume in $Å^3$, $h$ the Kyte–Doolittle index, and $A_{\text{max}}$ the Tien et al. reference area in $Å^2$.

**Table C1. Residue properties and standard side-chain atom names.**

| Residue | $q$ | $V$ | $h$ | $A_{\text{max}}$ | Side-chain atoms |
| --- | --- | --- | --- | --- | --- |
| A | 0 | 88.6 | 1.8 | 129 | CB |
| C | 0 | 108.5 | 2.5 | 167 | CB SG |
| D | -1 | 111.1 | -3.5 | 193 | CB CG OD1 OD2 |
| E | -1 | 138.4 | -3.5 | 223 | CB CG CD OE1 OE2 |
| F | 0 | 189.9 | 2.8 | 240 | CB CG CD1 CD2 CE1 CE2 CZ |
| G | 0 | 60.1 | -0.4 | 104 | $\varnothing$ |
| H | 0 | 153.2 | -3.2 | 224 | CB CG ND1 CD2 CE1 NE2 |
| I | 0 | 166.7 | 4.5 | 197 | CB CG1 CG2 CD1 |
| K | 1 | 168.6 | -3.9 | 236 | CB CG CD CE NZ |
| L | 0 | 166.7 | 3.8 | 201 | CB CG CD1 CD2 |
| M | 0 | 162.9 | 1.9 | 224 | CB CG SD CE |
| N | 0 | 114.1 | -3.5 | 195 | CB CG OD1 ND2 |
| P | 0 | 112.7 | -1.6 | 159 | CB CG CD |
| Q | 0 | 143.8 | -3.5 | 225 | CB CG CD OE1 NE2 |
| R | 1 | 173.4 | -4.5 | 274 | CB CG CD NE CZ NH1 NH2 |
| S | 0 | 89.0 | -0.8 | 155 | CB OG |
| T | 0 | 116.1 | -0.7 | 172 | CB OG1 CG2 |
| V | 0 | 140.0 | 4.2 | 174 | CB CG1 CG2 |
| W | 0 | 227.8 | -0.9 | 285 | CB CG CD1 CD2 NE1 CE2 CE3 CZ2 CZ3 CH2 |
| Y | 0 | 193.6 | -1.3 | 263 | CB CG CD1 CD2 CE1 CE2 CZ OH |

The signed volume change field records $V_b - V_w$ (with cavity-forming truncations taking negative values, or reported as positive volume loss $V_w - V_b$ in summary views). Distance is printed to two decimal places, area, volume change and exposure/burial percentages to one, and the site share of interface area to two. The record stores units and computation settings with the fields.

#### Sensitivity to compiler settings

Within 20 reference complexes (17 sequence clusters), one substitution per observed site was selected by a fixed hash of sample identity. Up to 16 sites per complex were taken in hash order. The same 214 sites were compiled at the default and with each alternative in Table C2 individually, yielding 8,132 records. Analysis compared site region, contact class, neighbor identity, packing and buried area with their default values. For sets of displayed partner identities $E, E_0$, the overlap was $|E \cap E_0|/|E \cup E_0|$, with an empty–empty comparison assigned 1. Typed overlap used (partner, class) pairs.

**Table C2. One-at-a-time perturbations of 18 parameters.**

| Parameter | Default | Alternatives |
| --- | ---: | --- |
| General contact distance (Å) | 5.0 | 4.5, 5.5 |
| Salt-bridge distance (Å) | 4.0 | 3.5, 4.5 |
| Hydrogen-bond upper distance (Å) | 3.5 | 3.2, 3.8 |
| Hydrogen-bond lower distance (Å) | 2.2 | 2.0, 2.4 |
| Hydrophobic distance (Å) | 4.5 | 4.0, 5.0 |
| Disulfide distance (Å) | 2.5 | 2.3, 2.7 |
| Metal coordination distance (Å) | 2.8 | 2.6, 3.0 |
| Aromatic centroid separation (Å) | 5.5 | 5.0, 6.0 |
| Parallel angle limit (°) | 30.0 | 20.0, 40.0 |
| T-shaped angle limit (°) | 60.0 | 50.0, 70.0 |
| Nearest-neighbor count | 8 | 6, 10 |
| Search radius (Å) | 12.0 | 10.0, 14.0 |
| Interface-area inclusion threshold ($Å^2$) | 1.0 | 0.5, 2.0 |
| Surface points per atom | 100 | 50, 200, 400 |
| Solvent probe radius (Å) | 1.4 | 1.2, 1.6 |
| Relative exposure threshold | 0.25 | 0.2, 0.3 |
| Loose packing boundary | 5.0 | 4.0, 6.0 |
| Tight packing boundary | 12.0 | 10.0, 14.0 |

At ten nearest neighbors the serializer still emitted at most eight fully typed records. Additional placeholder neighbors were excluded from overlap calculations. In the 100-to-400-point comparison, 210 of 214 sites retained their region. Reducing the hydrogen-bond upper limit to 3.2 Å changed one or more reference or projected contact classes at 131 sites, while all 214 sites retained the same displayed partner identities.

For a separate prediction check, ten sites from ten clusters had two predictions per site and setting for all six settings (120 model responses). The six settings were the default, a general contact cutoff of 4.5 or 5.5 Å, a hydrogen-bond upper distance of 3.2 or 3.8 Å, and 400 surface points. With $\bar{y}_{is}$ the two-run mean for site $i$ at setting $s$, the mean absolute shift $\frac{1}{10} \sum_i |\bar{y}_{is} - \bar{y}_{i0}|$ ranged from 0.0425 to 0.0975 kcal $mol^{-1}$ over these five perturbations. The prediction check used a common set of sites across settings.

#### Evaluation protocols and endpoints

**Single substitutions.** The scalar control contained eight values: interface area, number of interface residues, area buried at the edited site, its relative area in the complex, its interfacial contact count and the substitution’s changes in hydropathy, volume and charge. The alternative input supplied the serialized SEAMS record. The comparison used paired predictions for 4,191 records from 320 complexes. For the 96 complexes with at least ten variants each (3,548 records), we computed a rank correlation within each complex and averaged the correlations with equal weights (Single-site binding effects, Supplementary Table R2.1). Figure 2E groups the absolute errors of these SEAMS predictions by reference contact class and change in side-chain charge; a site can contribute to several contact strata through different partners. Supplementary Fig. R2.S1 illustrates the substitution with the largest reduction in absolute error across the paired records. For the separate four-representation cost pilot in Figure 2A, each of 20 substitutions had three model responses per representation, averaged within variant before computing MAE. Input tokens and estimated cost use individual requests, with recorded input and output charged at the study rates of $4 and $20 per million tokens.

**Multiple substitutions.** Figure 3 evaluates 34 double-mutant cycles using matched model requests and responses. For each cycle, both arms received the same sequences, edits and assay information, while the SEAMS arm appended the reference structural description. MAE for the total double-mutant effect used the mean of the three predictions for each variant (total-penalty MAE difference $-0.184$ kcal $mol^{-1}$, from 1.331 to 1.147 kcal $mol^{-1}$). The cycle-derived coupling used the double-mutant prediction minus the two single-mutant predictions, retaining the common reference throughout.

**Enzyme turnover.** The benchmark baseline supplied the enzyme class, substitution and substrate identity. The SEAMS enzyme record added substrate functional groups, pocket residues, the position of the edited site relative to the substrate, and the cofactor when identified. The baseline and full SEAMS yielded paired outputs for 2,150 records from 392 enzymes (Figure 4B,C). Figure 4D uses the 2,144 records from 391 enzymes with a prediction also available for the enzyme-context input, which retained the local enzyme structure, physicochemical properties and substrate name while omitting substrate chemistry and pose-derived geometry (Supplementary Table R4.2). The primary turnover denominator was the pooled arithmetic mean wild-type rate for the enzyme and substrate, checked against wild-type measurements from the same publication, pH and temperature. For the primary-table substrate contrasts, we calculated the log ratio separately on each substrate before taking their difference, retaining the substrate order used to score both arms. Supplementary Table R4.1 gives the thresholds and denominators for directional recall.

**Agent sessions.** The SEAMS–scalar comparison, the 20-variant trials in Figures 2A and 2F, the enzyme benchmark in Figure 4, the double-mutant cycle comparison and the 80-candidate batches used model identifier `claude-opus-5-5`. Figure 2A reports Pearson correlations for the single-substitution benchmark, and Supplementary Table R2.2 gives the identity-masking controls for Claude Sonnet 5.5 and GPT-5.6 Sol. Supplementary Tables R5.1–R5.4 give session budgets, completeness and consistency checks, and the token classes used for costing. For the full-list correlation we retained the submitted order, including a list with an adjacent inversion relative to its reported scores. The independent 117-variant comparison supplied identical numerical measurements in both arms and added chemical annotations in one, weighting each variant equally.

#### Molecular dynamics simulation protocol for paired starting poses

**System preparation.** For paired molecular dynamics comparisons on 2SNI and 3IVB, both arms shared construct boundaries, atom identities, assigned protonation states, and disulfide definitions, with common repairs supplying missing protein atoms before solvation. For 2SNI, the subtilisin Novo receptor was fitted and the 64-residue chymotrypsin inhibitor 2 fragment (Leu20–Gly83) was tracked, retaining both crystallographic calcium ions. Paired starting poses for 2SNI were drawn from matched pose-selection outputs under the same selection protocol (requiring SEAMS partner RMSD $\leq 1$ Å, $F_{\text{nat}} \geq 0.70$, and at least 0.5 Å lower RMSD than the paired control pose).

**Integration and equilibration.** Systems were built in LEaP using ff19SB, truncated-octahedral OPC solvent boxes with 12 Å padding, neutralizing counterions, and matched NaCl ion pairs at nominal 0.15 M ionic strength based on the mean initial water count across arms. Simulations ran on AMBER `pmemd.cuda` (PMEMD 26). Two minimizations of up to 10,000 cycles each used solute heavy-atom restraint weights of 10 and 5 kcal $\text{mol}^{-1}$ $\text{Å}^{-2}$. Constant-volume heating reached 300 K over 80 ps and held 300 K for 20 ps at restraint weight 5. Pressure equilibration ran for 100 ps each at restraint weights 2 and 0.5 kcal $\text{mol}^{-1}$ $\text{Å}^{-2}$, followed by 300 ps unrestrained equilibration. Production comprised four consecutive unrestrained 5 ns segments (20 ns total) at 300 K and 1 bar using a Langevin thermostat (2 $\text{ps}^{-1}$), isotropic Monte Carlo barostat, 2 fs time step, SHAKE constraints on bonds involving hydrogen, and a 10 Å direct-space cutoff. Random seeds were matched across arms within each system, velocity run, and stage. Frames were saved every 10 ps (2,000 frames per 20 ns trajectory), and CPPTRAJ reimaged complexes and stripped bulk water and ions prior to contact analysis.

**Contact and coverage analysis.** Figure 5E reports three paired 20 ns conventional trajectories of SPOP–macroH2A (3IVB), quantifying the fraction of saved frames in which Ala170 C$\beta$ lay within 4.5 Å of the nearest Phe102 aromatic ring carbon. The 2SNI restart rule, cumulative sampling-time definition, and matched continuous comparisons for Figure 5F are specified in Supplementary Table R5.7 and Supplementary Fig. R5.S1.

#### Restricted free energy of a chemical description

Let $X$ denote a molecular microstate with common reference measure $\mu$. Fix a description $Z = T(X)$ while varying the dimensionless perturbation strength $\lambda$. The reference energy $U_0$ and perturbation potential $V$ must be defined on the same state space. With inverse thermal energy $\beta$, write

$$p_\lambda(x) = \mathcal{Z}_\lambda^{-1} e^{-\beta[U_0(x)+\lambda V(x)]}, \qquad F_\lambda = -\beta^{-1} \log \mathcal{Z}_\lambda.$$

Assume $0 < \mathcal{Z}_0 < \infty$ and $\mathbb{E}_0[e^{tV}] < \infty$ in an open neighborhood of $t = 0$. These conditions justify the local expansions below. A trial ensemble can vary the weights $r$ of the description classes while retaining their reference conditional distributions,

$$\mathcal{Q}_Z = \{q(dx) = r(dz)\, p_0(dx \mid z), \quad r \ll p_0^Z\}, \qquad z = T(x).$$

Here $p_0^Z$ is the reference distribution of $Z$ and $r$ is normalized. The variational free energy is

$$\mathcal{F}_\lambda[q] = \mathbb{E}_q[U_0 + \lambda V] + \beta^{-1} \mathbb{E}_q[\log(dq/d\mu)].$$

Substituting the Boltzmann density gives $\mathcal{F}_\lambda[q] - F_\lambda = \beta^{-1} D_{\mathrm{KL}}(q \| p_\lambda)$. Since $q$ and $p_0$ share their within-class distribution, $D_{\mathrm{KL}}(q \| p_0) = D_{\mathrm{KL}}(r \| p_0^Z)$. With $m(z) = \mathbb{E}_0[V \mid Z = z]$, this yields

$$\mathcal{F}_\lambda[q] = F_0 + \lambda \mathbb{E}_r[m(Z)] + \beta^{-1} D_{\mathrm{KL}}(r \| p_0^Z).$$

Minimizing over $r$ gives $r_\lambda^*(dz) \propto e^{-\beta\lambda m(z)} p_0^Z(dz)$. The restricted minimum $F_\lambda^Z = \inf_{q \in \mathcal{Q}_Z} \mathcal{F}_\lambda[q]$ and the exact free energy obey

$$\begin{aligned} F_\lambda^Z - F_0 &= -\beta^{-1} \log \mathbb{E}_0[e^{-\beta\lambda m(Z)}], \\ F_\lambda - F_0 &= -\beta^{-1} \log \mathbb{E}_0[e^{-\beta\lambda V}]. \end{aligned}$$

Both slopes at zero equal $\mathbb{E}_0 V$. Their curvatures equal $-\beta \operatorname{Var}_0(m(Z))$ and $-\beta \operatorname{Var}_0(V)$, respectively. Total variance gives the leading free-energy gap

$$R_Z = \mathbb{E}_0[\operatorname{Var}_0(V \mid Z)], \qquad F_\lambda^Z - F_\lambda = \tfrac{1}{2} \beta \lambda^2 R_Z + O(\lambda^3).$$

The gap is nonnegative at all admissible $\lambda$ by the variational identity. Integrating the full conditional Boltzmann factor $\mathbb{E}_0[e^{-\beta\lambda V} \mid Z]$ inside each class recovers the exact partition function. The gap above measures the cost of fixing the within-class ensemble at its reference distribution. For the relative-entropy framework in molecular coarse-graining, see Shell (2008) and Chaimovich and Shell (2011).

#### Fisher information and the value of a query

Differentiate the log Boltzmann density at $\lambda = 0$ to obtain the full score $s_0(x) = -\beta[V(x) - \mathbb{E}_0 V]$. The score of $Z$ is its conditional expectation $s_0^Z(Z) = \mathbb{E}_0[s_0(X) \mid Z]$ (Pollard, 2013). Fisher information about $\lambda$ is the expected squared score. Conditional expectation thus removes exactly the within-class score variance,

$$
\begin{aligned}
I_X(0) - I_Z(0) &= \mathbb{E}_0[(s_0 - s_0^Z)^2] = \beta^2 R_Z, \\
F_\lambda^Z - F_\lambda &= \frac{\lambda^2}{2\beta}[I_X(0) - I_Z(0)] + O(\lambda^3).
\end{aligned}
$$

This relation describes local response along the specified Hamiltonian path. Applying it quantitatively to a protein requires an ensemble and a perturbation potential. Prediction errors reported for the experimental benchmarks are separate observables.

##### Refining a description with one or more queries

Suppose a query returns $Y$ and refines the description to $(Z, Y)$. Conditional total variance gives the reduction in the unresolved variance,

$$
R_Z - R_{Z,Y} = \mathbb{E}_0[(\mathbb{E}_0[V \mid Z, Y] - \mathbb{E}_0[V \mid Z])^2] \geq 0.
$$

The refined family contains the original one, so $F_\lambda^{Z,Y} \leq F_\lambda^Z$. For a query $a$ with cost $c_a > 0$, the idealized gain per unit cost is $(R_Z - R_{Z,Y_a})/c_a$. A bundle of queries uses the joint observation $Y_a$ and its joint cost. Estimation requires the joint distribution of $V, Z, Y_a$ and an observation model for noisy measurements. The agent experiments recorded actual tool calls and their costs.

##### An exactly solvable four-state example

Take four equiprobable reference states with $V = (-2, 0, 0, 2)$ and $\beta = 1$. Group states 1 and 2 together and states 3 and 4 together. The two conditional means are $-1$ and $+1$, and both within-class variances are one. The exact Boltzmann expectation is $\cosh^2 \lambda$, while the restricted expectation is $\cosh \lambda$. The gap equals $\log \cosh \lambda = \lambda^2/2 + O(\lambda^4)$, with $I_X(0) = 2$ and $I_Z(0) = 1$. An observation that resolves each individual state gives $R_{Z,Y} = 0$ and recovers the full free energy at every $\lambda$. All quantities in this illustration follow analytically from the four specified states.

#### Threshold sensitivity at the site and contact levels

We tightened the candidate hydrogen-bond upper distance limit from 3.5 to 3.2 Å at fixed coordinates. Each queried site contributed up to eight displayed partner records. A site counted once if any record changed class. Each record counted once per query. The same contact could appear in more than one query.

| Unit | Structure or projection | Changed / total | Percentage |
| --- | --- | ---: | ---: |
| Sites | Reference | 128 / 214 | 59.8 |
| Sites | Projected | 119 / 214 | 55.6 |
| Sites | Reference or projected | 131 / 214 | 61.2 |
| Records | Reference | 226 / 1,570 | 14.4 |
| Records | Projected | 203 / 1,570 | 12.9 |
| Records | Reference or projected | 235 / 1,570 | 15.0 |
| Across-interface records | Reference or projected | 21 / 393 | 5.3 |
| Within-partner records | Reference or projected | 214 / 1,177 | 18.2 |

All 214 sites retained the same displayed partners and reference distances. Of the 131 sites with any reclassification, 64 had a single reclassified record. The 21 changed across-interface records occurred at 19 of the 156 sites that displayed such contacts. In a separate ten-site comparison with two predictions per site and cutoff, tightening this threshold shifted the mean prediction by 0.0575 kcal $mol^{-1}$ in absolute terms, averaged across sites. The largest site-level shift was 0.25 kcal $mol^{-1}$.

#### Supplementary Table R2.2. Effect of masking identifiers on single-substitution predictions

In the primary four-representation benchmark with PDB identifiers, chain labels, and residue numbers masked (Fig. 2A), the mutation-only and SEAMS L20 inputs gave the following pooled Pearson correlations with measured binding changes across 3,945 variants (125 sequence clusters).

| Model | Mutation only | SEAMS L20 | Difference in $r$ |
| --- | ---: | ---: | ---: |
| Claude Sonnet 5.5 | 0.251 | 0.541 | +0.290 |
| GPT-5.6 Sol | 0.203 | 0.430 | +0.227 |

*Paired identifier controls.* An independent paired control run compared predictions with visible versus masked identifiers across the same 3,945 variants (125 sequence clusters; 11,835 sample–representation combinations). A permutation assigned sample codes; PDB and chain identifiers were remapped, residue numbering was shifted consistently within each sample, and local-coordinate inputs additionally received a rigid rotation and translation preserving interatomic distances. Because this paired control used an independent evaluation pass, its masked SEAMS-minus-substitution shifts (+0.200 and +0.166) differ modestly in absolute scale from the primary L20 pass above while confirming the same directional gain.

| Model | Paired comparison | $\Delta r$ |
| --- | --- | ---: |
| Claude Sonnet 5.5 | Visible minus masked, substitution only | +0.335 |
| Claude Sonnet 5.5 | Visible minus masked, SEAMS | +0.182 |
| Claude Sonnet 5.5 | SEAMS minus substitution only, masked | +0.200 |
| Claude Sonnet 5.5 | SEAMS minus substitution only, visible | +0.046 |
| GPT-5.6 Sol | Visible minus masked, substitution only | +0.310 |
| GPT-5.6 Sol | Visible minus masked, SEAMS | +0.002 |
| GPT-5.6 Sol | SEAMS minus substitution only, masked | +0.166 |
| GPT-5.6 Sol | SEAMS minus substitution only, visible | −0.142 |

In one substitution-only prompt, the visible fields were `1FC2`, partners `C|D`, and substitution `NC2F`. Their replacements were `CPX-B5E7CF`, `M|U`, and `NM347F`. This comparison estimates sensitivity to explicit identity cues; conserved sequences and recognizable geometry can still inform previously published systems.
